# PAST: enhancing pathology foundation models with synthesized spatial transcriptomics in a composable framework

**DOI:** 10.64898/2026.12.23.776577

**Authors:** Xinyuan Li, Chunhui Yang, Guanxing Chen, Pengwei Hu, Lei Wang, Zhen Wang, Zhenhao Guo, Zhu-Hong You, Zhi-An Huang, Yu-An Huang

**Author notes:** These authors contributed equally: Xinyuan Li, Chunhui Yang. Corresponding Authors: Dr. Yu-An Huang, Dr. Zhi-An Huang, Dr. Zhu-Hong You.

## Abstract

Pathology foundation models (PFMs) encode whole-slide images (WSIs) without molecular context, whereas spatial transcriptomics (ST) remains difficult to scale clinically. ST synthesis methods predict local spatial transcriptomic profiles from histology, yet whether these predictions improve PFMs reading the same image is unclear. We introduce PAST, a composable framework coupling any pretrained PFM with any ST synthesizer via histologically guided, weakly supervised morphology–transcriptomic alignment. Across 230 experiments spanning five PFMs, five synthesizers and six task categories, PAST generally outperforms PFM-only baselines in all evaluation settings. With approximately 100 training slides per cohort, PAST improves WSI classification and achieves its largest gains in survival prediction, averaging 4.30% and strengthening patient risk stratification. Alignment also reduces tissue-type confusion and improves image retrieval, report generation and visual question answering using only aligned morphology embeddings, establishing synthesized transcriptomic profiles as a scalable molecular prior for H&E pathology.

## Main

Whole-slide images (WSIs) are the primary source of morphological information in clinical pathology and the main input used to train pathology foundation models (PFMs)^1, 2^. In recent years, high-performing PFMs such as CONCH^3^, UNI^4^, PLIP^5^, Prov-GigaPath^6^ and Virchow2^7^, pretrained on large collections of histology images, have established a new paradigm for general-purpose pathology representations, demonstrating strong generalization across tasks such as disease classification and survival prediction^8, 9^. Because they learn almost exclusively from morphology cues such as tissue architecture and cellular morphology, however, these models lack direct access to the molecular states underlying those phenotypes^10, 11^.

Spatial transcriptomics (ST) has opened a new perspective for directly linking tissue morphology to molecular state by measuring gene expression at defined locations across tissue^12, 13^. Building on paired histology–ST datasets, ST synthesis methods including ST-Net^14^, BLEEP^15^, STImage^16^, STEM^17^ and MISO^18^ have pioneered and advanced the paradigm of predicting spatial transcriptomic profiles directly from histology images^19–21^. These studies show that molecular state can be inferred from morphology, but evaluation has centred on transcriptome reconstruction and molecular analysis^14–18, 20^. Whether H&E image-synthesized transcriptomic priors improve patient-level pathology tasks across PFMs, synthesis methods and clinical endpoints has not been established. Because molecular state is tightly coupled to cell phenotype and tissue morphology^10, 13^, these priors offer a scalable way to complement purely visual PFMs without requiring large-scale paired WSI–ST measurements.

We present PAST (Pathology foundation models Augmented with Synthesized Transcriptomic priors), a composable framework that uses histological information to guide cross-modal learning, bringing together tissue morphology and spatial transcriptomic profiles synthesized from the same image (Fig. 1). Notably, PAST can couple any pretrained PFM with any ST synthesis method at the level of their representations. It uses weakly supervised contrastive learning to align visual and transcriptomic features in a shared latent space^22, 23^, then adaptively fuses them through a mixture-of-experts (MoE) module^24^. The architecture decouples the PFM, the ST synthesis method and the downstream task module, allowing each component to be replaced independently and different combinations to be compared under a common evaluation protocol. We evaluated this framework in a combinatorial benchmark of 230 experiments across nine datasets comprising 2,047 WSIs and approximately 282 million image patches, spanning five PFMs, five ST synthesis methods and six task families: WSI classification, survival prediction, patch classification, image retrieval, report generation and visual question answering (VQA).

**Fig. 1.**
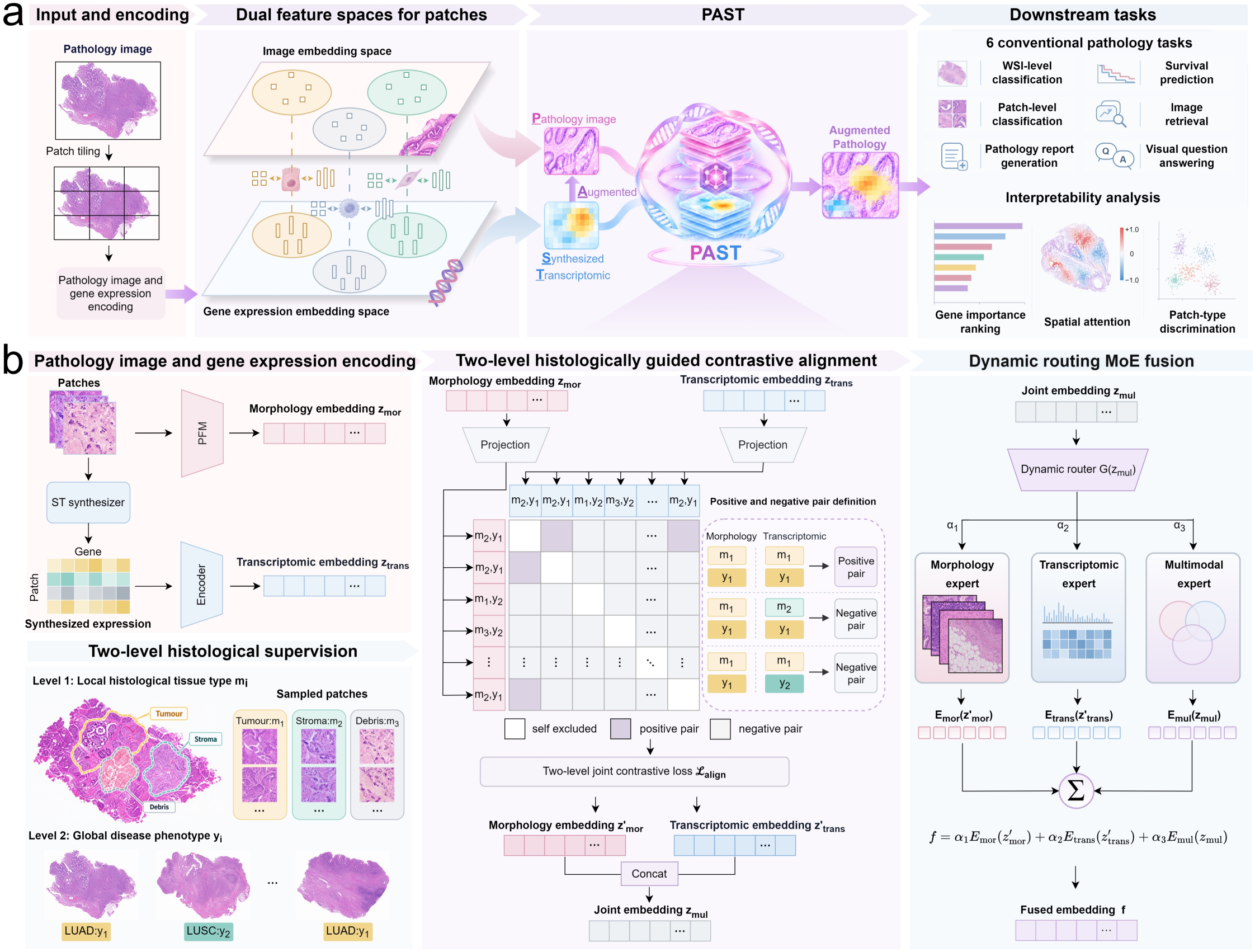
Overview architecture of PAST. **a**, Overall workflow of PAST. WSIs are tiled into image patches, from which morphological features and image-synthesized gene expression features are extracted to form dual patch-level feature spaces. Cross-modal alignment and fusion integrate these synthesized ST priors with visual representations to support six downstream pathology task families and interpretability analyses.. **b**, Detailed architecture of PAST. For each patch, a frozen PFM and an offline-trained ST synthesizer followed by a transcriptomic encoder extract initial morphological and transcriptomic embeddings, respectively. Two-level histologically guided weakly supervised contrastive learning, supervised jointly by Level 1 local histological tissue types and Level 2 global disease phenotypes, aligns both modalities in a shared latent space, and the resulting morphological and transcriptomic embeddings are concatenated into a joint embedding. A dynamic-routing mixture-of-experts module comprising morphology, transcriptomic and multimodal experts then assigns patch-specific routing weights via a router to produce the fused representation.

PAST outperformed matched PFM-only baselines in most model–task combinations, achieving statistically significant gains across all six task families. The magnitude of improvement varied by PFM, dataset and task, with larger gains for weaker visual backbones and for tasks where PFM-only baselines still left substantial room for improvement. Analyses of spatial attention, expert routing, tissue-level representations and gene-level attribution further showed that PAST shifts attention towards tumour-associated tissue and uses locally matched, biologically relevant molecular signals. Together, these results establish H&E image-synthesized transcriptomic priors as a scalable molecular complement to visual pathology representations and provide a modular framework for integrating these priors into pretrained PFMs.

## Results

### Synthesized transcriptomic priors consistently improve PFMs across a combinatorial benchmark

To test whether H&E image-synthesized transcriptomic priors improve PFMs across architectures and tasks, we built a combinatorial benchmark on nine downstream datasets comprising 2,047 WSIs and approximately 282 million image patches. Crossing the five pretrained PFMs, five ST synthesis methods and six task families yielded 230 model–task experiments. Of these, 130 configurations had replicated runs and were used for paired comparisons against the corresponding PFM-only baselines, while the full breakdown of repeated and single-run configurations is summarized in Supplementary Table 1.

PAST outperformed the corresponding PFM-only baseline in most combinations of PFM, ST synthesis method and task (Fig. 2a; Supplementary Fig. 1), and paired comparisons favoured PAST in all 10 evaluation settings (two-sided Wilcoxon signed-rank test, *P* < 0.01 in each setting; Fig. 2b). Averaged over the remaining two dimensions, relative improvements ranged from 0.35% to 4.30% across the six task families, from 1.13% to 2.23% across PFMs, and from 1.33% to 2.53% across ST synthesis methods. Here, Fig. 2a shows relative percentage changes. Because MISO does not operate on standalone image patches, it was not evaluated in patch-level tasks.

**Fig. 2.**
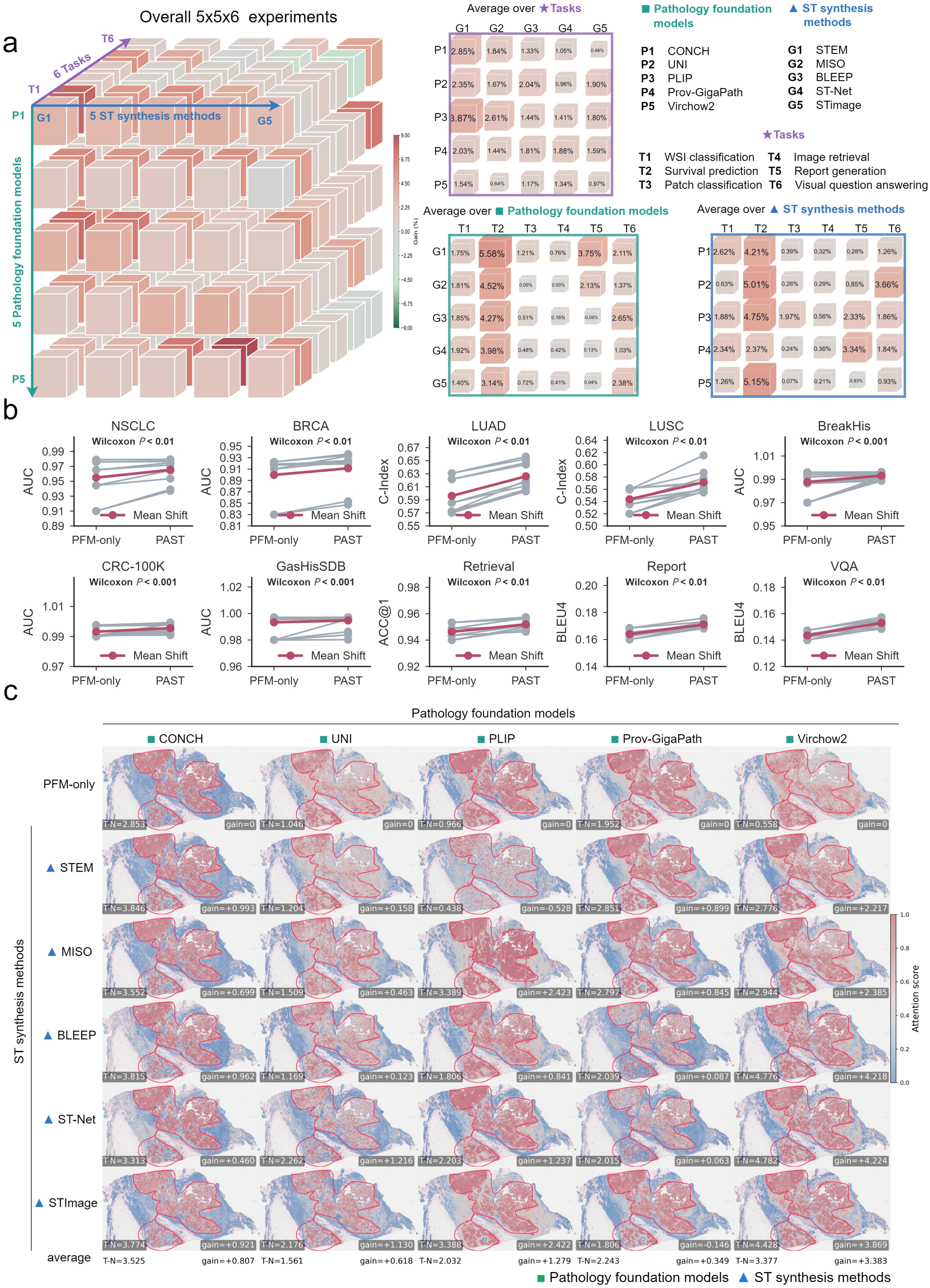
Performance gains and spatial attention patterns across PAST configurations. **a**, Relative performance gains (%) across five PFMs (P1–P5), five ST synthesis methods (G1–G5) and six task families (T1–T6) compared with matched PFM-only baselines, with projection matrices showing mean gains averaged over tasks (★), PFMs (▪) and ST synthesis methods (▴). Grey cells (0.00% for MISO on standalone patch tasks T3 and T4) denote unevaluated settings lacking slide-level coordinates. **b**, Paired comparisons between PFM-only baselines and PAST across 10 evaluation settings, measured by area under the receiver operating characteristic curve (AUC), concordance index (C-index), top-1 accuracy (ACC@1) or BLEU-4. Grey lines connect paired PFM–synthesizer scores (*n* = 20 pairs for BreakHis, CRC-100K, GasHisSDB and retrieval; *n* = 10 pairs using STEM and MISO for all other settings); red points and lines mark group means and mean shifts. *P* values are from two-sided Wilcoxon signed-rank tests. **c**, Spatial attention maps on a representative WSI across five PFMs (columns) for PFM-only and five ST synthesis configurations (rows). Red contours mark pathologist-annotated tumour regions; colours show slide-wise min–max normalized attention (0–1). T−N is the difference in mean unnormalized attention between tumour and non-tumour regions, gain is the change in T−N versus PFM-only, and the bottom row shows means across synthesizers.

Across the six task families, the mean relative gain from PAST varied with baseline performance: in patch classification, because PFM-only baseline values of the area under the receiver operating characteristic curve (AUC) were already near 0.99 on datasets such as NCT-CRC-HE-100K (hereafter CRC-100K)^25^, PAST yielded its smallest mean relative gain of 0.35%; by contrast, in survival prediction, where PFM-only baselines reached concordance index (C-index) values of only 0.55–0.60^26^, PAST achieved its largest mean relative gain of 4.30%. Across PFMs, relative gains were likewise largest for PLIP (2.23%) and smallest for Virchow2 (1.13%). Thus, the size of the gain tracked both task demands and baseline performance, with H&E image-synthesized transcriptomic priors adding the most where morphology representations alone left room for improvement.

To examine how these priors affect spatial localization within a slide, we compared the difference in mean unnormalized attention weights inside and outside pathologist-annotated tumour contours (T−N) on a representative WSI (Fig. 2c). Relative to the matched PFM-only baseline, PAST increased T−N in 23 of 25 PFM–synthesizer configurations, with decreases only in PLIP with STEM and Prov-GigaPath with STImage. This indicates that introducing synthesized spatial transcriptomic profiles shifts the model’s attention more towards the tumour region.

### PAST improves whole-slide classification and survival prediction

Both WSI subtyping and patient risk estimation require aggregating local tissue patterns across a whole slide^27, 28^. To test whether adding synthesized patch-level spatial transcriptomic profiles improves these slide-level decisions, we first evaluated WSI classification on TCGA-NSCLC^29, 30^ and TCGA-BRCA^31, 32^ using STEM and MISO. Because pretrained PFMs already capture broad slide-level morphological patterns, we froze the backbones and trained only the downstream aggregation and classification modules on approximately 100 slides per cohort (10% of the available slides), preserving the generalization learned during pretraining without refitting the models to the full cohorts^4, 28^. Even with this small training fraction, PAST raised mean AUC across the five PFMs from 0.9243 to 0.9369 with STEM and 0.9374 with MISO, and increased mean ACC from 0.8776 to 0.8926 and 0.8929, respectively (Fig. 3a,b). Across the pooled PFM distributions, both AUC and ACC shifted upward under STEM and MISO (Fig. 3c,d; Supplementary Fig. 2a,b), with all 10 PFM–synthesizer pairs improving in both cohorts (*P* = 0.002 in each). Baseline performance varied across backbones, from a mean AUC of 0.866 for PLIP to 0.942 for UNI, and gains followed the same inverse pattern: PLIP gained 2.76 percentage points, whereas Virchow2, which already had a high baseline, gained 0.73 percentage points.

**Fig. 3.**
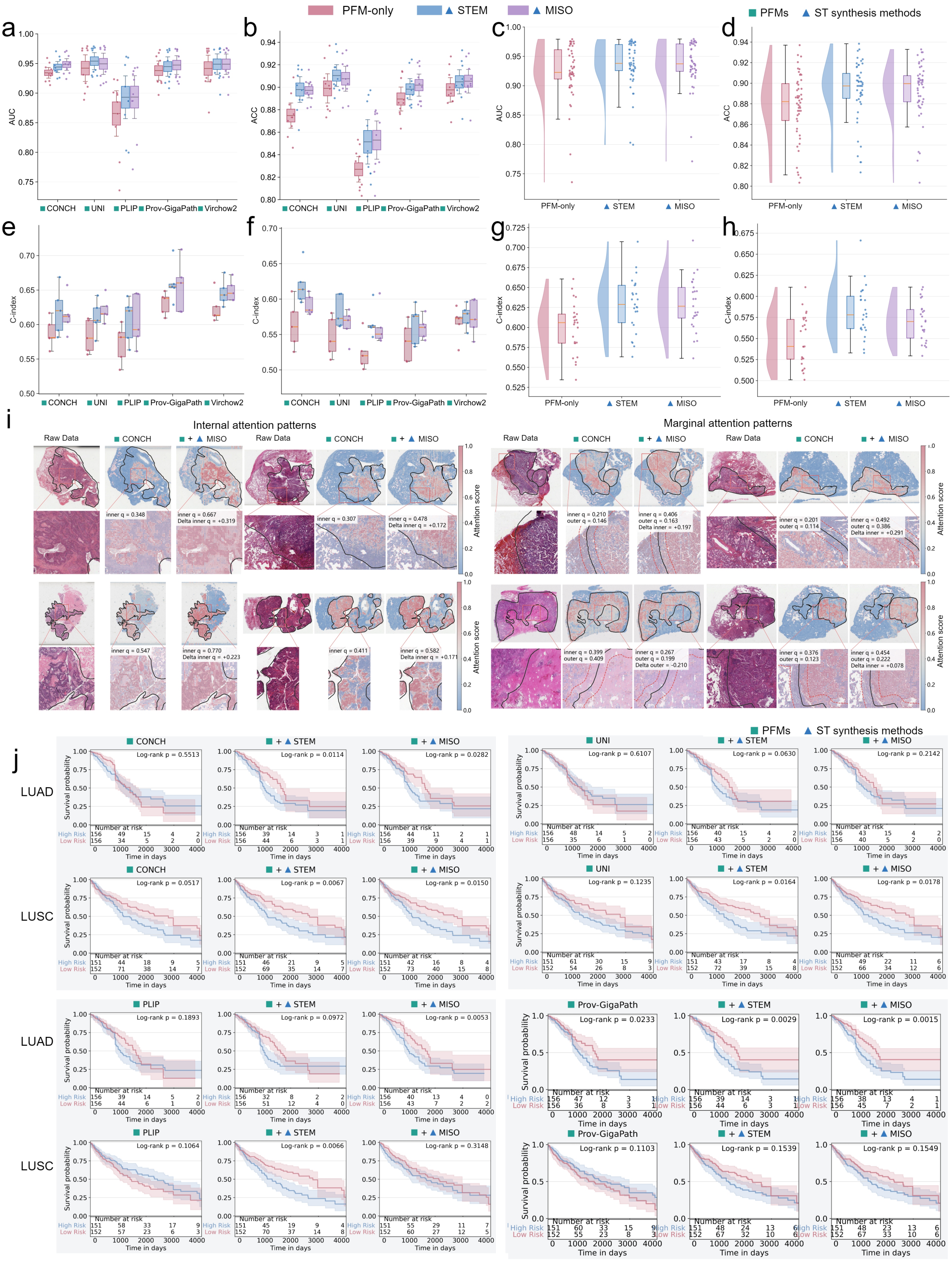
PAST performance in whole-slide image classification and survival prediction. **a**–**d**, AUC (**a**,**c**) and accuracy (ACC; **b**,**d**) for WSI classification across TCGA-NSCLC and TCGA-BRCA, grouped by PFM (**a**,**b**; *n* = 10 runs per box, five repeats per cohort) or pooled across all five PFMs (**c**,**d**; *n* = 50 runs per condition). **e**–**h**, C-index for survival prediction on TCGA-LUAD (**e**,**g**) and TCGA-LUSC (**f**,**h**), grouped by PFM (**e**,**f**; *n* = 5 runs per box) or pooled across PFMs (**g**,**h**; *n* = 25 runs per condition). In **a**–**h**, points denote individual runs, orange lines mark means, boxes span the interquartile range (IQR; 25th–75th percentiles), whiskers extend to 1.5 × IQR, and half-violins (**c**,**d**,**g**,**h**) show kernel density. **i**, Representative attention maps at tumour interiors (Internal) and borders (Marginal), comparing H&E images, CONCH alone and CONCH+MISO, with boxed regions magnified below. Black contours mark pathologist-annotated tumour boundaries; colours show min–max normalized attention (0–1). Regional mean patch attention inside and outside the contour is denoted by inner *q* and outer *q*, with Delta indicating changes versus CONCH alone. **j**, Kaplan–Meier survival curves for high- and low-risk groups split at the median predicted risk score on TCGA-LUAD and TCGA-LUSC across four PFMs, alone or with STEM or MISO. Shaded bands indicate 95% confidence intervals; *P* values are from two-sided log-rank tests.

To determine where within a slide these gains arise, we examined attention maps in pathologist-annotated regions of tumour interior and tumour margin, summarizing regional attention by the mean score *q* (Fig. 3i). Inside tumour interiors, CONCH augmented with MISO produced higher *q* values than CONCH alone in every slide examined, increasing by up to 0.32. In the magnified views, this added attention was concentrated over tumour cells while surrounding stroma remained at lower weights. At the tumour margin, augmentation increased *q* by an average of 0.189 inside the tumour contour in three examples and decreased *q* by 0.210 outside the contour in a fourth example. Both shifts produced a steeper drop in attention across the tumour border, and in the magnified views the transition from high to low attention lay closer to the annotated boundary.

To test whether synthesized spatial transcriptomic profiles also improves patient risk estimation, we evaluated survival prediction on TCGA-LUAD and TCGA-LUSC using a comparable training budget of approximately 100 slides per cohort (20% of each cohort), discretizing survival times into quartiles from uncensored training patients^26, 33^ and measuring the C-index^34^ (Fig. 3e,f). All 10 PFM–synthesizer pairs improved in both cohorts: mean C-index rose from 0.5995 to 0.6288 on TCGA-LUAD and from 0.5481 to 0.5758 on TCGA-LUSC, with STEM and MISO yielding similar gains within each cohort (Fig. 3g,h; Supplementary Fig. 2c).

Splitting patients at the median predicted risk score into high- and low-risk groups further showed that these C-index gains improved patient stratification in Kaplan–Meier survival analysis (Fig. 3j; Supplementary Fig. 2d). With PFM-only models, survival differed significantly between risk groups in only 1 of 10 PFM–cohort combinations. With PAST, significant separation was reached in 11 of 20 combinations across STEM and MISO. For CONCH on TCGA-LUAD, for instance, the log-rank *P* value changed from 0.5513 at baseline to 0.0114 with STEM and 0.0282 with MISO. Virchow2 was the main exception: its risk groups on TCGA-LUAD did not separate significantly under either synthesizer, although STEM reached significance on TCGA-LUSC.

### PAST reduces tissue-type confusions in patch classification and retrieval

Slide-level tasks pool patches through multiple-instance learning (MIL)^27, 28^, so their metrics do not show which tissue types are classified differently after transcriptomic priors are added. We therefore further evaluated PAST on patch-level classification, which scores each patch independently and allows us to examine error patterns class by class^35^. On CRC-100K, PLIP alone misclassified 36% of stroma (STR) patches and 14% of debris (DEB) patches as smooth muscle (MUS). Adding STEM priors reduced these two error rates by 12.58 and 12.98 percentage points, raising STR recall by 18.29 percentage points to 0.74 and DEB recall by 13.28 percentage points to 0.99 (Fig. 4e). Representative patches from the large-scale CRC-100K cohort illustrate the same pattern across four classes (Fig. 4d; Supplementary Fig. 3b): the PFM-only model labelled DEB patches as MUS, adipose tissue mainly as MUS, lymphocytes as DEB or normal mucosa (NORM), and mucus as NORM, whereas PAST classified all of these examples correctly. In the *t*-SNE embedding^36^ of CONCH features, patches misclassified by the PFM-only model lay inside another class cluster or along cluster borders, and PAST with STEM or ST-Net moved them into the clusters of their true tissue classes (Fig. 4f; Supplementary Fig. 4).

**Fig. 4.**
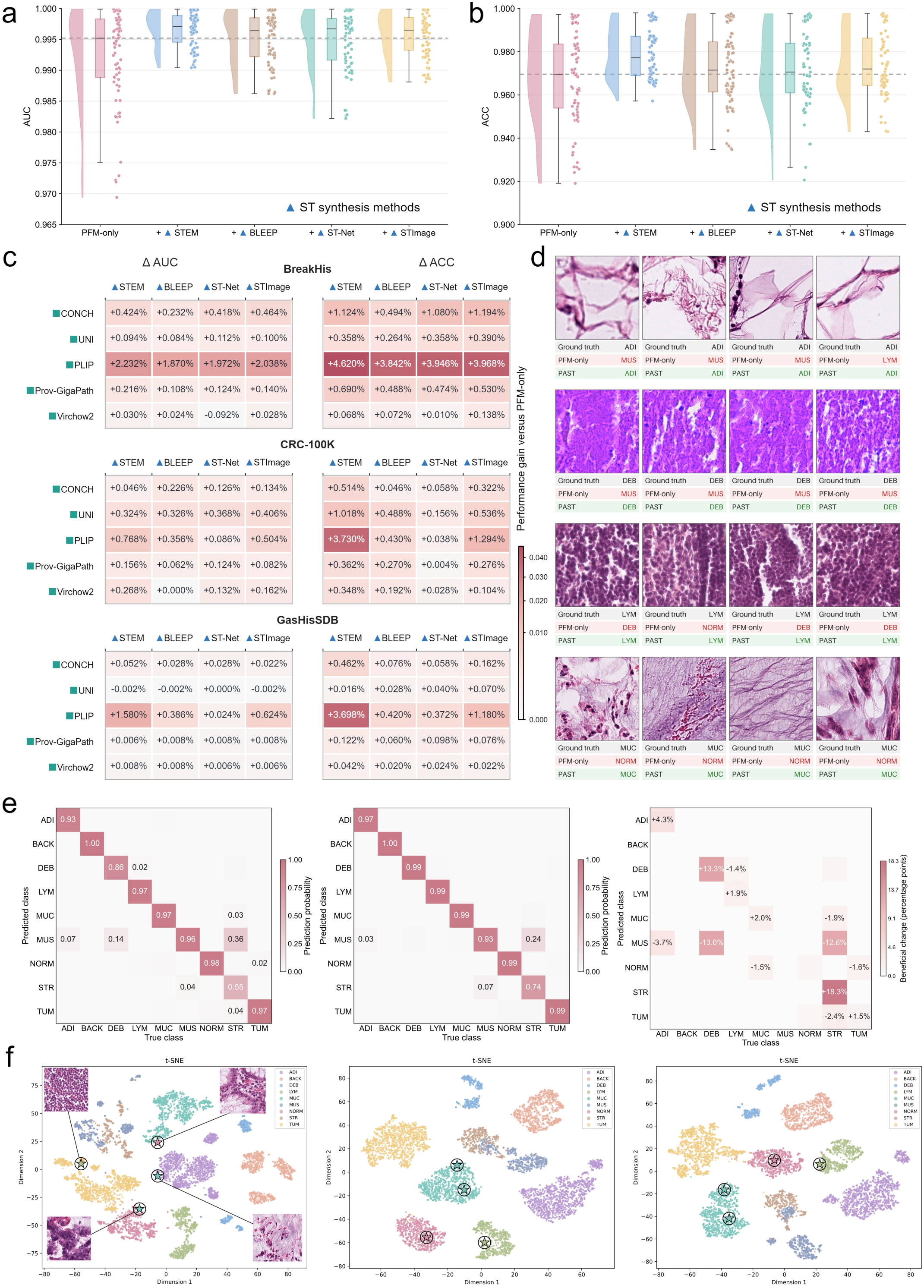
PAST performance and representation analysis in patch classification. **a**,**b**, Pooled AUC (**a**) and ACC (**b**) distributions for patch classification comparing PFM-only baselines with PAST configurations coupled with STEM, BLEEP, ST-Net or STImage (*n* = 75 experimental runs per condition, pooling five runs across five PFMs on BreakHis, CRC-100K and GasHisSDB). Points represent individual runs, half-violins show kernel density estimates, centre lines indicate medians, boxes span the 25th to 75th percentiles (IQR), whiskers extend to 1.5 × IQR, and horizontal dashed lines mark the PFM-only group median. **c**, Relative percentage changes in AUC (Δ AUC) and ACC (Δ ACC) compared with the matched PFM-only baseline for each PFM–synthesizer pair on BreakHis, CRC-100K and GasHisSDB. **d**, Representative patches from CRC-100K misclassified by the PFM-only baseline and correctly classified by PAST across four tissue rows: adipose tissue (ADI), debris (DEB), lymphocytes (LYM) and mucus (MUC), with ground-truth and predicted labels (MUS, smooth muscle; NORM, normal colon mucosa) listed beneath each patch. **e**, Row-normalized confusion matrices for nine-class tissue classification on CRC-100K (BACK, background; STR, cancer-associated stroma; TUM, colorectal adenocarcinoma epithelium) using PLIP alone (left) and PLIP augmented with STEM (centre), alongside their difference in percentage points (right, PAST minus PFM-only, where pink shading indicates the magnitude of beneficial change in diagonal recall or off-diagonal error reduction). **f**, Two-dimensional *t*-SNE visualizations of CRC-100K patch representations from CONCH alone (left), CONCH augmented with STEM (centre) and CONCH augmented with ST-Net (right), coloured by tissue class. Circled stars mark representative patches (H&E thumbnails shown in the left panel) misclassified by CONCH alone and moved into their true class clusters after PAST augmentation.

Across BreakHis^37^, CRC-100K^25^ and GasHisSDB^38^, PAST increased accuracy in every one of the 60 combinations of PFM, ST synthesizer and dataset, and increased AUC in 56 of them (Fig. 4a–c; Supplementary Fig. 3a). Even with high morphology baselines, mean AUC across the three datasets rose from 0.9926 to 0.9948–0.9967 and mean ACC rose from 0.9705 to 0.9716–0.9785. Consistent with the slide-level tasks, gains varied with baseline performance: PLIP gained up to 4.62% in ACC on BreakHis, 3.73% on CRC-100K and 3.70% on GasHisSDB, whereas UNI and Virchow2, whose baseline accuracy was already high, showed smaller gains.

Because patch classification still relies on the fused representation and a trained classifier, we next tested image retrieval on CRC-100K, where patches are ranked solely by *L*_2_ distance between aligned morphology embeddings without fusion or classifier weights^39^ (Fig. 5a). Even without the transcriptomic branch or a classifier at inference, top-1 retrieval accuracy (ACC@1) increased in 19 of the 20 PFM–synthesizer combinations, from 94.29–95.62% at baseline to 94.68–96.03% with PAST, with the largest gains in PLIP and CONCH and the smallest in Virchow2. At the level of individual queries, nearest-neighbour matches showed the same error correction seen in classification (Fig. 5b). For a representative STR query, the PFM-only embedding returned an MUS patch among its top four matches, mirroring the STR-to-MUS confusion in classification (Fig. 4e); it likewise returned two STR patches for a lymphocyte query and one tumour patch for a NORM query. With PAST, all four nearest neighbours returned for each of these queries belonged to the same tissue class as the query, indicating that cross-modal alignment directly improves class separation within the morphology embedding itself.

**Fig. 5.**
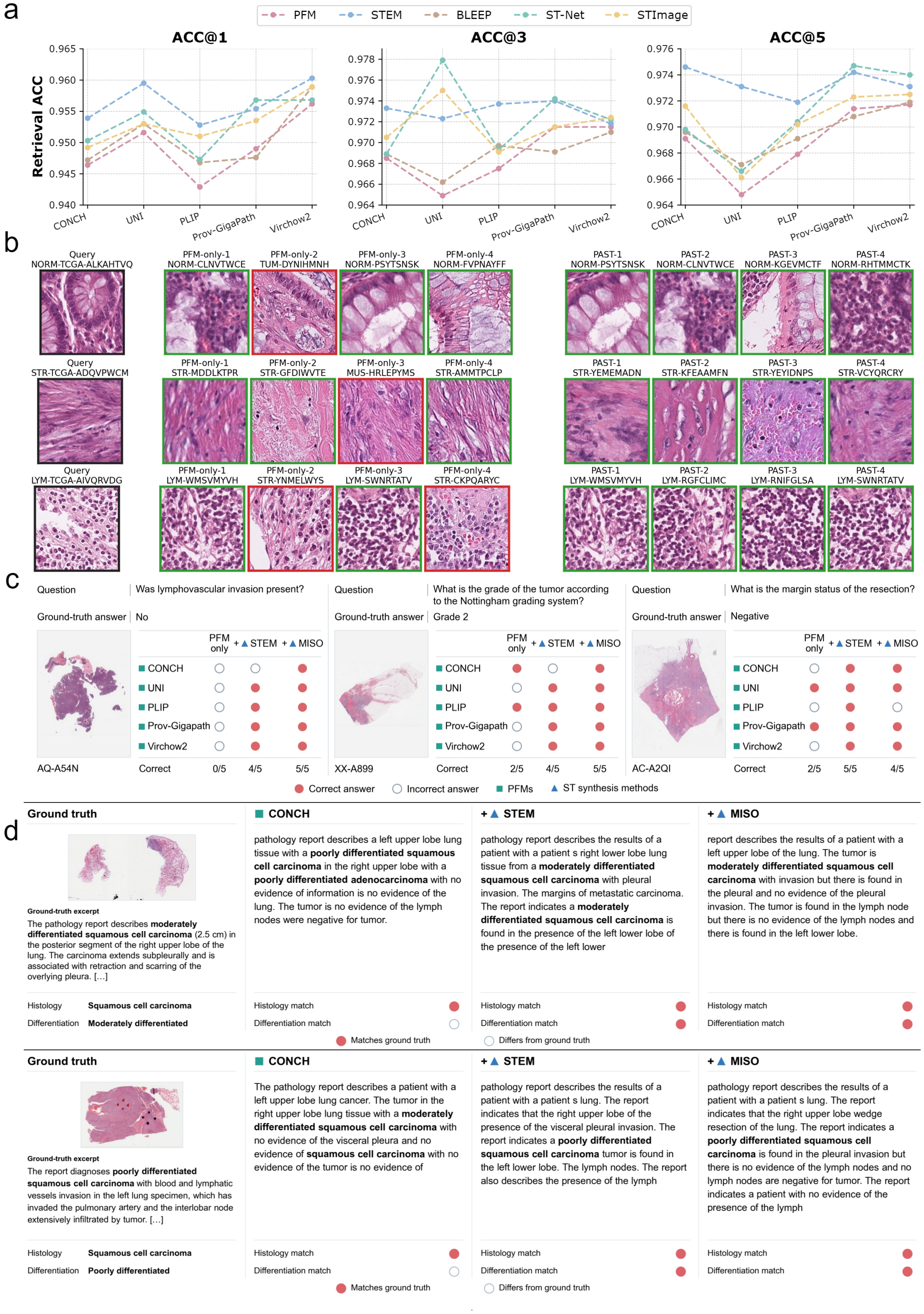
PAST performance in image retrieval, visual question answering and pathology report generation. **a**, Top-1 (ACC@1), top-3 (ACC@3) and top-5 (ACC@5) patch retrieval accuracy on CRC-100K comparing raw PFM embeddings with morphology embeddings aligned using STEM, BLEEP, ST-Net or STImage priors; dashed lines trace each configuration across the five PFMs. **b**, Representative CRC-100K query patches and their top-4 nearest neighbours retrieved using PFM-only versus PAST-aligned morphology embeddings across normal colon mucosa (NORM), cancer-associated stroma (STR) and lymphocytes (LYM). Green and red borders denote retrieved patches matching or mismatching the query tissue class, respectively. **c**, Three representative slide-level clinical VQA cases from the breast cancer WSI-VQA dataset, displaying the WSI, question, ground-truth answer and per-model correctness across five PFMs using PFM-only, STEM-aligned or MISO-aligned morphology embeddings. Filled red and open grey circles indicate correct and incorrect answers, respectively, and bottom ratios (Correct) summarize the number of PFMs answering correctly out of five. **d**, Representative pathology report excerpts generated from CONCH alone and its STEM- and MISO-aligned morphology embeddings on two lung cancer WSIs from the TCGA WSI-Report test set, shown alongside the WSI and ground-truth report excerpt. Bold text highlights key diagnostic attributes; filled red and open grey circles denote agreement and disagreement, respectively, with the ground-truth report on histological type and differentiation grade.

### PAST improves diagnostic attribute accuracy in generated reports and answers to slide-level questions

Pathology reports and answers to clinical questions require statements about the whole slide, including the tumour’s histological type, differentiation grade and resection margin status^40, 41^. Report generation and VQA are the two tasks in the benchmark that produce such free-text outputs, and both take only the aligned morphology representation as input at inference.

We evaluated generated pathology reports against ground-truth reports and VQA responses against reference answers by word and phrase overlap using BLEU-1 to BLEU-4^42^, METEOR^43^ and ROUGE-L^44^. On TCGA WSI-Report^45, 46^, mean BLEU-4 across the five PFMs rose from 0.1684 at baseline to 0.1759 with STEM and 0.1750 with MISO, while BLEU-1, BLEU-2, BLEU-3, METEOR and ROUGE-L increased in 9, 10, 10, 8 and 9 of the 10 PFM–synthesizer combinations, respectively. Averaged across the two synthesizers, PLIP showed the largest BLEU-4 gain at 0.00925 and Virchow2 the smallest at 0.00460 (Supplementary Table 2).

To examine how specific diagnostic attributes changed in the generated text, we inspected two representative lung cancer slides from the test set (Fig. 5d). On the first slide, where the reference report documented moderately differentiated squamous cell carcinoma, the CONCH-only model misstated the grade as poorly differentiated and also mentioned adenocarcinoma, whereas both STEM- and MISO-aligned models matched the reference in histological type and differentiation grade. On the second slide, where the reference report specified poorly differentiated squamous cell carcinoma, the CONCH-only model named the histology correctly but understated the grade as moderately differentiated, while both aligned models matched both histological type and differentiation grade.

Whereas report generation summarizes an entire slide in a free-text narrative, VQA queries specific clinical attributes of a slide directly. To examine whether aligned morphology embeddings also improve such targeted clinical question answering, we evaluated PAST on the breast cancer WSI-VQA dataset^47^. Replacing raw PFM features with the aligned morphology embedding improved overall answer similarity across the test set, raising mean BLEU-1 from 0.3535 to 0.3609 with STEM and 0.3583 with MISO, with PLIP gaining 0.01140 and CONCH gaining 0.00105 (Supplementary Table 3). When evaluated on three representative clinical questions across all five PFMs (Fig. 5c), none of the five PFM-only models answered the lymphovascular invasion question correctly, compared with 4 of 5 models after STEM alignment and 5 of 5 after MISO alignment. Over the same five PFMs, correct responses rose from 2 of 5 at baseline to 4 of 5 with STEM and 5 of 5 with MISO for Nottingham grade, and from 2 of 5 to 5 of 5 and 4 of 5 for resection margin status.

### PAST leverages transcriptomic priors across multiple levels

To examine how PAST uses H&E image-synthesized transcriptomic priors internally, we traced the pipeline across three levels: spatial attention within slides, patch representation geometry, and expert routing and gene attribution (Fig. 6). Because the MoE module receives the aligned morphology and ST embeddings after projection from raw features and predicted gene counts, we analysed both the fused model and the individual experts.

**Fig. 6.**
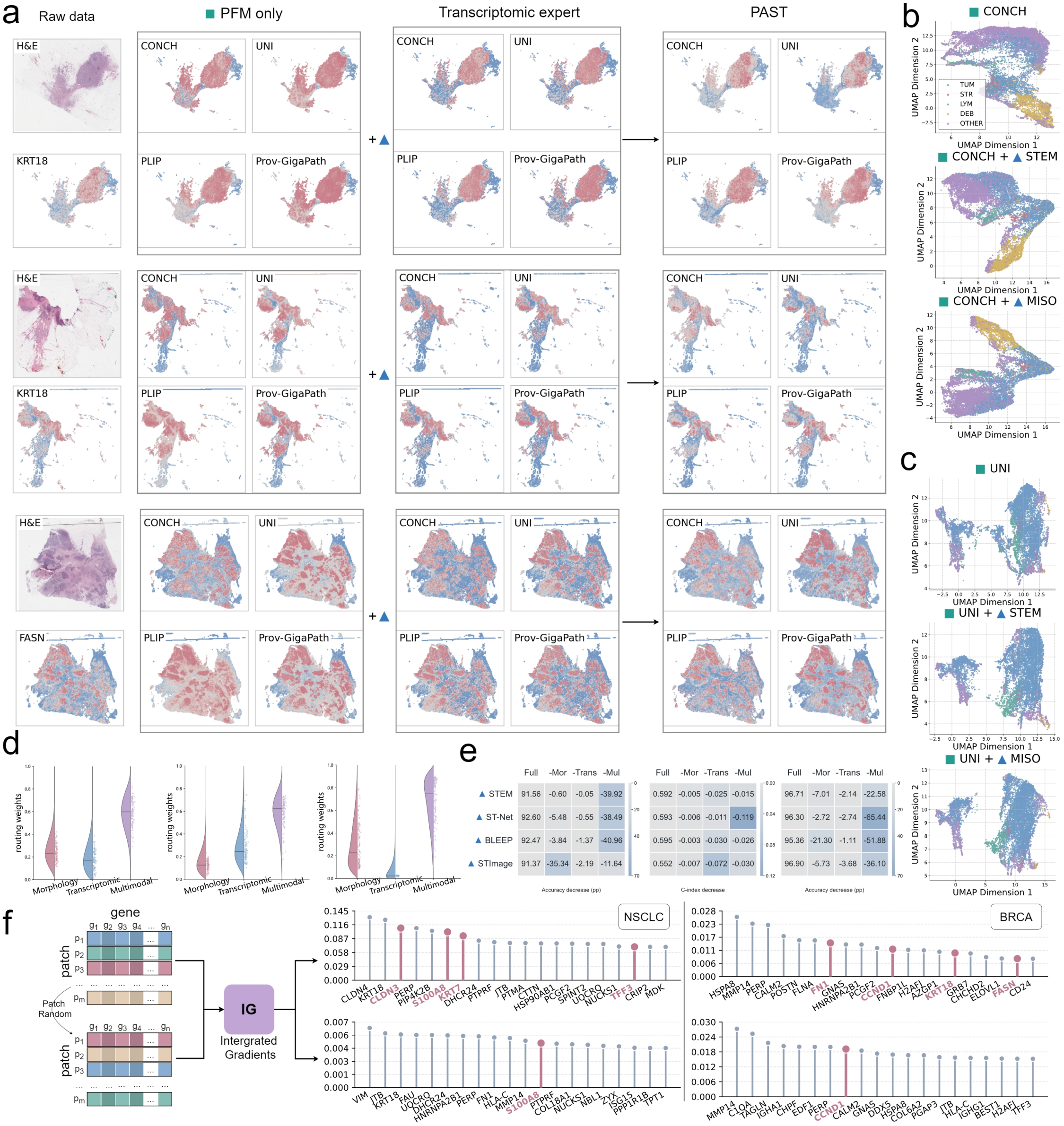
Multi-level mechanistic interpretability of PAST. **a**, H&E images, predicted reference-gene expression (*KRT18* for two invasive lobular carcinoma slides, top and middle; *FASN* for one invasive ductal carcinoma slide, bottom) and spatial attention maps across four PFMs under PFM-only, transcriptomic-expert and PAST configurations on TCGA-BRCA. Warm and cool colours denote high and low normalized scores. **b**,**c**, UMAP visualizations of TCGA-NSCLC patch embeddings from CONCH (**b**) and UNI (**c**), alone or with STEM or MISO priors, coloured by tissue class (TUM, tumour; STR, stroma; LYM, lymphocyte; DEB, debris; OTHER, other tissue). **d**, Routing-weight distributions for the morphology, transcriptomic and multimodal experts across WSI classification (left), survival prediction (centre) and patch classification (right); points denote individual runs, half-violins show kernel density and black lines mark medians. **e**, Expert-masking ablation across four ST synthesizers for WSI classification (left), survival prediction (centre) and patch classification (right). Full shows unmasked accuracy (%) or C-index; −Mor, −Trans and −Mul show changes (in percentage points, pp, or C-index units) after zeroing the morphology, transcriptomic or multimodal expert weight. **f**, Gene-level integrated gradients (IG) attribution. Left, workflow comparing PAST with a control randomly exchanging patch transcriptomic vectors within each WSI. Right, top 20 of 200 genes ranked by mean IG score on TCGA-NSCLC and TCGA-BRCA for PAST (top) and the permuted control (bottom); red stems highlight five tracked cancer-associated genes per cohort.

Across two invasive lobular carcinoma slides and one invasive ductal carcinoma slide, we compared attention maps from the PFM-only baseline, the transcriptomic expert and full PAST against the synthesized spatial transcriptomic profiles of a gene with reported specificity for each subtype, namely *KRT18* for lobular carcinoma^32, 48^ and *FASN* for ductal carcinoma^49^ (Fig. 6a). The PFM-only models captured informative areas but distributed high attention diffusely over large contiguous regions of the slide. By contrast, the transcriptomic expert, which reads only the aligned expression features, concentrated on regions with high expression of the reference gene.

When PAST fused both branches, its attention became sharper than that of the PFM-only baseline and overlapped the same high-expression tumour regions.

In UMAP visualizations^50^ of CONCH and UNI patch embeddings on NSCLC, tissue classes in the PFM-only models were dispersed and overlapped along cluster borders, whereas adding STEM or MISO priors pulled patches of the same class into tighter, better-separated clusters (Fig. 6b,c; Supplementary Fig. 5 shows the remaining backbones on NSCLC and the BRCA cohort). This clearer separation between tissue types aligns with the reduced tissue-type confusions observed in patch classification.

Examining patch-level routing weights in the MoE module showed that PAST allocates branch capacity differently across tasks (Fig. 6d). Although the multimodal expert received the largest average share in all three evaluated tasks, the transcriptomic expert’s share rose steeply from 2.15% in patch classification and 17.03% in WSI classification to 28.30% in survival prediction. To test how much each branch contributes to task performance, we masked one expert at a time by zeroing its routing weight while keeping the other two experts active across four ST synthesizers (Fig. 6e). Performance declined across every masking comparison, and the dominant branch matched the routing distribution. In WSI classification and patch classification, masking the multimodal expert caused the largest accuracy drops in most tested synthesizers, with reductions of 38.49–40.96 percentage points in WSI classification and 22.58–65.44 percentage points in patch classification, compared with 0.60–35.34 and 2.72–21.30 percentage points when masking the morphology expert, and 0.05–2.19 and 1.11–3.68 percentage points when masking the transcriptomic expert alone. In survival prediction, masking the transcriptomic expert produced the largest C-index declines in three of the four tested synthesizers, dropping by 0.025 with STEM, 0.030 with BLEEP and 0.072 with STImage, compared with declines of 0.015, 0.026 and 0.030 when masking the multimodal expert. Thus, in the task where PAST achieved its largest benchmark gain, the model both routed the highest weight to the transcriptomic branch and depended most heavily on it for prognostic ranking.

Finally, we used integrated gradients^51^ to rank all 200 input genes in the transcriptomic branch for subtype classification and tracked five genes with reported specificity for each cancer type: *TFF3*, *CLDN3*, *KRT7*, *MUC1* and *S100A8* for NSCLC^52–56^, and *CTSB*, *FASN*, *CCND1*, *KRT18* and *FN1* for BRCA^48, 49, 57–59^ (Fig. 6f). Four of the five tracked genes ranked among the top 20 contributors in each cohort. When we randomly exchanged synthesized spatial transcriptomic profiles vectors across patches within each WSI, only one of the five genes remained in the top 20 in either cancer type. Disrupting the local pairing between each patch and its synthesized spatial transcriptomic profiles profile caused most of these cancer-associated genes to drop out of the top 20 contributors, showing that the transcriptomic branch captures spatially matched, cancer-specific gene signals that are not directly supplied to the morphology branch alone. This local correspondence helps explain how synthesized spatial transcriptomic profiles profile anchors spatial attention and refines tissue representations across tasks.

## Discussion

ST synthesis models have largely been evaluated by how accurately they reconstruct gene expression from histology^14–18, 60^, leaving open whether synthesized spatial transcriptomic profiles profile improves clinical prediction when strong PFMs already read the same image. Because reconstruction accuracy and downstream task utility can diverge, we built PAST to treat image-synthesized expression as a patch-level molecular prior learned from paired tissue and transferred at inference to routine H&E slides. Our findings show that this prior acts through two distinct mechanisms. It can contribute directly through multimodal fusion to improve patient-level prediction and sharpen attention across tumour boundaries, and it can reshape morphology embeddings during contrastive alignment so that retrieval, report generation and VQA improve even when the transcriptomic branch and fusion module are omitted at inference. Evaluating ST synthesis methods on downstream clinical tasks therefore provides a necessary complement to gene-level reconstruction benchmarks.

Comparing tasks and visual backbones revealed why synthesized spatial transcriptomic profiles profile helps more in some settings than others: relative gains were largest in survival prediction and in weaker visual backbones such as PLIP, and smaller in tasks such as patch classification where PFM-only baselines were already high, or in larger models such as Virchow2. Expert routing and masking analyses match this pattern. In patch classification, where tissue classes are already separable from morphology, the transcriptomic expert received only 2.15% of the routing weight and alignment mainly tightened visual class boundaries to reduce specific confusions such as stroma or debris mistaken for smooth muscle. In survival prediction, where patient outcomes depend on biological states that morphology expresses less directly^11, 26^, the transcriptomic expert’s routing share rose to 28.30% and masking it caused larger C-index declines than masking the multimodal expert, lifting significant risk-group separation from 1 of 10 PFM–cohort combinations at baseline to 11 of 20. Unlike slide-level pathology reports, which provide sparse global text supervision, synthesized ST priors supply dense, quantitative molecular cues at patch resolution and can still add value to vision–language backbones such as PLIP and CONCH^3, 5, 61^.

Because paired histology and ST data are needed only offline to train the synthesizers, PAST runs entirely on routine H&E slides at inference without wet-lab sequencing costs^19, 21^. Decoupling the visual backbone, the ST synthesizer and the downstream task module also enables existing foundation models to gain molecular priors without retraining their large backbones, yielding consistent WSI classification improvements even when downstream modules are fitted on approximately 100 slides per cohort. Moreover, although our synthesizers predicted a fixed 200-gene panel selected on HER2ST^62^, integrated gradients and spatial permutation showed that cancer-associated genes within this panel carried locally specific predictive signals in both breast and lung cohorts, indicating that core epithelial, stromal and metabolic expression axes captured in a compact panel can support multiple downstream tasks.

Even with these gains, image-synthesized expression remains a morphology-derived approximation with clear biological and technical boundaries. High predicted expression of an epithelial marker in a region may reflect a greater number of epithelial cells instead of a change in expression per cell. These two sources produce the same predicted value but have different biological meanings. Shuffling expression profiles among patches reduced the prominence of cancer-associated genes in attribution, showing that local correspondence between morphology and gene signal mattered. Separating cell-composition effects from cell-state effects, however, requires cell-resolved expression measurements from the same tissue^63, 64^. In addition, standard overlap metrics in report generation and VQA do not directly measure cohort-wide factual accuracy on individual diagnostic attributes, which we inspected only in representative cases; systematic attribute-level auditing across full test cohorts remains to be performed. Finally, prediction fidelity depends on the underlying ST synthesizer and on alignment with its training tissue distribution, so generalization to rarer tumour types, different tissue preparations and broader gene panels will require larger paired ST cohorts^60^. Because PAST separates the PFM, ST synthesizer and task head, stronger foundation models and pan-tissue ST synthesizers can be substituted independently as they emerge, making it straightforward to test whether clinical gains scale further with synthesis accuracy.

## Methods

### Overview of the PAST benchmark framework

#### Framework overview

PAST augments the patch representations of a pretrained PFM with transcriptomic priors synthesized from the same image (Fig. 1). Each WSI is first tiled into fixed-size patches and encoded along two parallel branches: a pretrained PFM extracts morphological features, while an ST synthesizer trained offline on paired histology–expression data predicts a patch-level gene-expression profile that is mapped into a transcriptomic embedding (Fig. 1a, left; Fig. 1b, top left). To supervise cross-modal learning on downstream cohorts that lack measured expression and manual region contours, each patch is associated with two levels of weak supervision: a Level 1 local histological tissue type assigned by zero-shot classification and a Level 2 global disease or task phenotype from the slide label (Fig. 1b, bottom left). Two-level histologically guided contrastive alignment then maps both modalities into a shared latent space where embeddings matching in both local tissue type and global phenotype lie close together across modalities (Fig. 1b, middle). Finally, the aligned embeddings are concatenated for dynamic routing and fused patch by patch through an MoE module with morphology, transcriptomic and multimodal experts (Fig. 1b, right), supporting six downstream pathology task families and interpretability analyses (Fig. 1a, right).

#### Datasets

We used two types of data across 10 datasets in total: paired histology–expression data to train and validate the ST synthesizers, and downstream pathology cohorts without measured gene expression to evaluate the augmented PFMs. HER2ST is the only dataset containing paired histology and expression measurements^62^, and it was used solely to train and validate the synthesizers. The remaining nine datasets supported 2,047 WSIs and approximately 282 million patches across six task families: WSI classification, survival prediction, patch classification, image retrieval, report generation and VQA. Five PFMs and five ST synthesis methods were combined over these datasets, giving 230 model–task experiments. Replicated runs were available for 130 of them, and only these entered the paired comparisons. Supplementary Table 1 summarizes the run counts and coverage across all task–dataset–synthesizer configurations.

### Patch-level feature extraction from two modalities

#### Patch-level histological tissue partitioning

Gigapixel whole-slide images contain heterogeneous tissue microenvironments in which tumour epithelium is mixed with stroma, infiltrating lymphocytes, necrotic debris and normal tissue structures, whereas clinical cohorts typically provide only a single slide-level label without manual region contours. Treating all patches from a slide uniformly ignores this intratumoral heterogeneity, so we tiled every slide into fixed-size patches and partitioned them into histological tissue categories during data preparation. WSIs were read with OpenSlide^65^ at ×20 magnification and tiled into non-overlapping 224 × 224-pixel patches. To remove empty slide background, each patch was converted to 8-bit greyscale, pixels with intensity ≥ 220 were marked as background, and patches in which background pixels exceeded 50% of the patch area were discarded^35^. Datasets already supplied as defined regions of interest or pre-tiled images were rescaled to 224 × 224 pixels without further background filtering. Because the ST synthesizers were also trained on 224 × 224-pixel spot-centred crops, every downstream patch gave a matched tissue region for both PFM feature extraction and gene-expression prediction. We then categorized each tissue patch by zero-shot classification with the vision–language foundation model CONCH^3^. Using CONCH’s aligned image and text encoders, normalized morphology embeddings of each patch were matched by cosine similarity against text-prompt embeddings of histological tissue descriptions to assign every patch to one of five categories: tumour, stroma, lymphocyte, tumour debris and other, with adipose tissue, background, mucus, smooth muscle and blood grouped into other. Keeping tumour, stroma, lymphocyte and tumour debris separate retains the main intratumoral and microenvironment compartments relevant to diagnosis and prognosis, while merging the remaining benign or less frequent structures into other avoids splitting non-tumour areas into sparse classes and keeps the same five-category scheme applicable across organs and cohorts. This zero-shot labelling was run once per dataset and shared across all five PFM configurations, so comparisons across visual backbones and ST synthesizers used an identical histological partition without manual pathologist annotation. The resulting category served as the Level 1 local histological tissue label *m*_*i*_ of patch *i* and entered PAST twice: paired with the Level 2 global slide label *y*_*i*_ to provide two-level weak supervision during cross-modal alignment (Fig. 1b, bottom left), and used to index learnable per-tissue attention biases during slide-level MIL pooling.

#### Pathology foundation models

Five publicly available PFMs supplied the patch-level morphology features *f*_mor_ : CONCH^3^, UNI^4^, PLIP^5^, Prov-GigaPath^6^ and Virchow2^7^. All five models were used strictly as frozen feature extractors with their official pretrained weights, and each received 224 × 224-pixel patches normalized using the channel means and standard deviations specified by its official preprocessing protocol so that extracted features retained the input statistics of pretraining. Models pretrained on TCGA slides were excluded so that downstream evaluation on TCGA cohorts would not be confounded by pretraining data overlap. Specifically, the backbone, pretraining and patch representation of each model are detailed below.

CONCH^3^ is a vision–language model trained under the CoCa contrastive–captioning objective on more than 1.17 million histopathology image–caption pairs. Its vision trunk is a 12-layer, 12-head ViT-B/16 (about 90 million vision-encoder parameters, 16 × 16-pixel patch tokens, 768 hidden width) topped by a 256-query attentional pooler, from which we extracted the unprojected 512-dimensional morphology embedding per patch.

UNI^4^ is a self-supervised vision backbone built on a 24-layer, 16-head ViT-L/16 (about 307 million parameters, 16 × 16-pixel tokens, 1,024 hidden width), pretrained with DINOv2 on Mass-100K comprising roughly 100 million tissue patches from more than 100,000 non-TCGA WSIs, and returns a 1,024-dimensional class-token embedding per patch.

PLIP^5^ adopts a CLIP vision–language architecture with a 12-layer, 12-head ViT-B/32 image encoder (about 87 million vision-encoder parameters, 32 × 32-pixel tokens, 768 hidden width), contrastively pretrained on 208,414 pathology image–text pairs from OpenPath, and outputs a 512-dimensional projected morphology embedding per patch.

Prov-GigaPath^6^ provides a tile-level encoder based on a 40-layer, 24-head ViT-g/14 with SwiGLU feed-forward blocks (about 1.1 billion parameters, 14 × 14-pixel tokens, 1,536 hidden width), pretrained via DINOv2 on approximately 1.3 billion tiles from 171,189 clinical WSIs, and outputs a 1,536-dimensional class-token embedding per patch.

Virchow2^7^ uses a 32-layer, 16-head ViT-H/14 (about 632 million parameters, 14 × 14-pixel tokens, 1,280 hidden width with register tokens) pretrained under a mixed-magnification (×5– ×40) DINOv2 objective across approximately 3.1 million WSIs, producing patch representations from its 1,280-dimensional transformer hidden state.

#### Spatial transcriptomics synthesizers

Five representative ST synthesis methods spanning distinct modelling paradigms were used to predict spatial transcriptomic profiles from histology: ST-Net^14^, BLEEP^15^, STImage^16^, STEM^17^ and MISO^18^. Network architecture and loss formulation followed each method’s official implementation. Specifically, the model design, training and inference of each method are detailed below.

ST-Net^14^ formulates expression synthesis as direct point regression, feeding 224 × 224-pixel patches with random flip and 90° rotation augmentations into an ImageNet-pretrained DenseNet-121 backbone whose final linear layer predicts log-transformed expression across the target gene panel. The model was trained under mean squared error (MSE) loss using stochastic gradient descent with a learning rate of 1×10^-6^, momentum of 0.9 and a batch size of 128 for 50 epochs.

BLEEP^15^ infers expression through bimodal contrastive retrieval in a shared embedding space. It pairs an ImageNet-pretrained ResNet-50 image encoder (224 × 224-pixel input, 2,048-dimensional trunk) with a fully connected expression encoder and projects both branches into a 256-dimensional latent space, trained under a symmetric cross-entropy contrastive loss (temperature 1.0) using AdamW with a learning rate of 1×10^-3^, weight decay of 1×10^-3^ and a batch size of 128. At inference, each query patch retrieves the top 50 nearest reference spots from the training set by dot-product similarity and averages their measured expression profiles.

STImage^16^ models count over-dispersion through a probabilistic regression network (CNN-NB). Each 224 × 224-pixel patch crop is resized internally to the backbone’s required 299 × 299-pixel input tensor and passed through a pretrained ResNet-50 trunk into two separate parametric heads that estimate per-gene dispersion (*r*, via Softplus) and probability (*p*, via Softmax) parameters of a negative binomial distribution, taking the distribution mean as the predicted expression. Training minimized negative binomial negative log-likelihood using the Adam optimizer with a learning rate of 1×10^-4^ and a batch size of 64 for up to 100 epochs with early stopping.

STEM^17^ formulates spatial expression inference as conditional diffusion generation. Visual condition vectors extracted from 224 × 224-pixel patches are supplied alongside learnable gene-count and gene-identity embeddings to a Diffusion Transformer (DiT) score network under a denoising diffusion probabilistic model objective. The model was trained with noise-prediction MSE loss using AdamW at a constant learning rate of 1×10^-4^, a batch size of 256 and an exponential moving average decay of 0.9999 for 200 epochs, averaging multiple conditional reverse-diffusion samples per patch at inference.

MISO^18^ combines multiscale visual encoding with local spatial context. Using a self-supervised ViT-B/16 encoder (Phikon), it extracts both 224 × 224-pixel tile-level features and internal 16 × 16-pixel sub-patch features, then aggregates microenvironment context across a spatial *k*-nearest-neighbour graph (*k* = 37) built from slide coordinates via local-attention MIL under a scale-invariant cosine-similarity loss optimized with AdamW.

All five synthesizers were retrained separately on HER2ST^62^ using a shared training–validation split, target gene panel and spot-to-image correspondence. The gene panel was defined on the training split alone by ranking genes by expression level and variability and retaining a fixed panel of 200 genes, with the validation split taking no part in selection. Every spot was extracted as a 224 × 224-pixel centre crop around its spatial coordinates to match the 224 × 224-pixel downstream patch grid; models operating at 224 × 224 pixels read the crop directly, whereas STImage resized the same crop to 299 × 299 pixels without altering the underlying tissue field of view. Each trained synthesizer returned a 200-dimensional predicted expression vector *f*_trans_ for every downstream patch, and measured HER2ST expression was never accessed at inference. Because MISO requires slide-level spatial coordinates to build its *k*-nearest-neighbour graph, standalone patch-level tasks were evaluated with STEM, BLEEP, ST-Net and STImage.

### Two-level histologically guided contrastive alignment

Before fusion, we aligned the morphology feature *f*_mor_ of each patch and its synthesized transcriptomic feature *f*_trans_ in a shared latent space through weakly supervised contrastive learning^22, 23^ (Fig. 1b, middle). Two modality-specific encoders first mapped the two features to equal dimensionality:

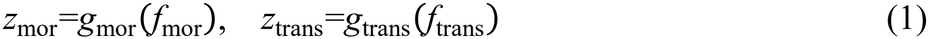

During alignment, modality-specific projection heads mapped each encoded embedding (z_mor_ or z_trans_) to a unit-normalized vector *u_i_* to compute the contrastive loss. Because downstream slides carry neither measured spatial transcriptomics nor manual patch-level annotations, alignment relied on two weak supervisory signals for each embedding *i* in a dual-modality training batch *I* (Fig. 1b, bottom left): the Level 1 local histological tissue type *m_i_* assigned automatically to its source patch by zero-shot classification with CONCH, and the Level 2 global disease or task label *y_i_* inherited from the slide (or sample) annotation. Combining them into a joint label *L_i_*= (*m_i_*, *y_i_*), two projected embeddings formed a positive pair only when both labels matched; any pair that differed in either *m_i_* or *y_i_* was treated as negative. For an anchor *i*∈ *I*, the positive set *P*(*i)* therefore held every other embedding in the batch, from either modality, that shared its joint label *L_i_*, and *A(i)* = *I*∖{*i*} held all embeddings in the batch except anchor *i* itself:

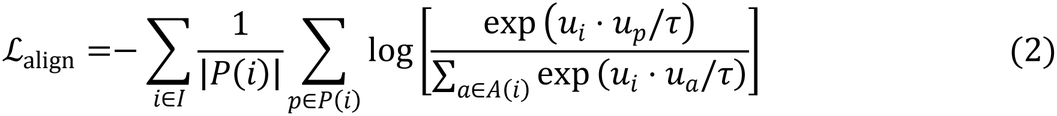

with τ= 0.07. Supervising alignment with *y_i_* alone would pull together histologically unrelated patches from slides with the same diagnosis, such as stroma and tumour epithelium within one cancer subtype; pairing *m_i_* with *y_i_* restricts positive matching to patches that agree in both local tissue type and global task label without manual region annotation^23^. After alignment training, the projection heads were discarded, and the aligned embeddings output by the frozen encoders, denoted *z*′_mor_ and *z*′_trans_, were concatenated into the joint multimodal embedding *z*_mul_ = [*z*′_mor_; *z*′_trans_].

### Dynamic-routing MoE fusion

The MoE module fused the aligned representations through three parallel experts^24^ (Fig. 1b, right): a morphology expert (*E*_mor_) reading *z*′_mor_, a transcriptomic expert (*E*_trans_) reading *z*′_trans_, and a multimodal expert (*E*_mul_) reading their *concatenation z_mul_*. A dynamic routing network *G*(·) applied to *z*_mul_ produced softmax-normalized routing weights [α_1_, α_2_, α_3_] = *G*(*z*_mul_) for the three experts on each patch:

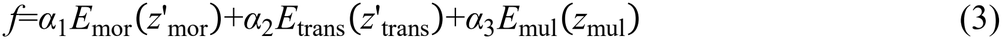

yielding the fused patch embedding *f*. Because routing weights are computed patch by patch, the balance between morphological and transcriptomic evidence can differ across regions within a single slide.

### Tissue-type-guided slide-level aggregation

Slide-level tasks pooled the fused patch representations by gated-attention MIL^27, 28^. The attention score of patch *i* carried an additional learnable bias indexed by its histological tissue label:

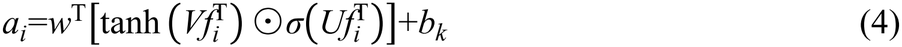

where *f_i_* is the fused embedding of patch *i*, *w*, *V* and *U* are learnable parameters, and *b_k_* is the bias for tissue category *m_i_* = *k*. All five biases were initialized at zero, so training started from unbiased gated attention and the model learned per-tissue offsets. After softmax normalization across the *N* patches of a slide, the slide representation was

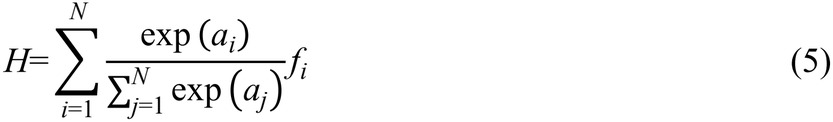

### Model training protocol

#### PFM-only baseline setup

Each PAST configuration was compared with a baseline built on the same PFM. The baseline used the same patches, data splits and training settings as PAST, and its MIL module (where used) and task head read the PFM features directly without cross-modal alignment or MoE fusion.

#### Two-stage optimization

Neither the PFMs nor the ST synthesizers were updated during downstream training: the PFMs extracted morphology features with their released weights, and the synthesizers were trained on HER2ST and applied unchanged to the downstream slides. The parameters fitted on each downstream training split were therefore those of the alignment encoders, the contrastive projection heads, the MoE module, the tissue-type-guided MIL where used and the task head. Training proceeded in two stages. In the first stage, the alignment encoders and projection heads were fitted with the alignment loss, after which the projection heads were discarded and the encoders were kept frozen. In the second stage, the MoE module, the MIL where used and the task head were fitted with the task loss.

#### Training budget

Across all four slide-level tasks, training sets were sized to approximately 100 WSIs per cohort, corresponding to 10% of slides in WSI classification, report generation and VQA, with roughly 1:2:7 splits, and 20% in the smaller survival cohorts. Because pretrained PFMs already carry broad morphological priors from large-scale pretraining, downstream training fits only the lightweight projection, fusion and task modules on top of the frozen backbones while preserving generalization; the remaining slides formed the validation and test splits. Data splits for patch-level tasks are detailed under each task below. In WSI classification and survival prediction, each patient contributed at most one slide so that no patient appeared in more than one split. Each of the 130 replicated configurations was run five times, with every PAST run paired against the PFM-only baseline on the same cross-validation fold.

### Evaluation across six downstream task families

#### Downstream representation interfaces

The six downstream task families (Fig. 1a, top right) differ in the representation they read from PAST and in how their outputs are evaluated. Patch classification passes the fused patch representation *f* directly to a linear head without pooling. WSI classification and survival prediction pass *f* through the tissue-type-guided MIL module to obtain *H* for a slide-level head. Image retrieval, report generation and VQA take the aligned morphology embedding *z*′_mor_ alone and bypass the fusion module, measuring what alignment by itself contributes to the morphology representation separately from the transcriptomic branch. Datasets, data splits, training settings and evaluation metrics for each task family are detailed below.

#### WSI classification

Slide-level subtype classification read the fused representation through the tissue-type-guided MIL and passed the resulting slide representation to a linear classification head. The classifier was trained with a 0.7:0.3 weighted sum of slide-level cross-entropy loss and CLAM instance-level clustering loss. All five ST synthesizers were evaluated on two TCGA cohorts, with five replicated runs for STEM and MISO and single runs for BLEEP, ST-Net and STImage (Supplementary Table 1). Performance was measured by AUC and ACC.

TCGA-NSCLC was used to distinguish lung adenocarcinoma (LUAD) from lung squamous cell carcinoma (LUSC)^29, 30^. Of 541 LUAD and 512 LUSC samples, 10 slides lacked a magnification annotation and were removed. The remaining 1,043 WSIs were split into 104 training, 209 validation and 730 test slides. TCGA-BRCA was used to distinguish invasive ductal carcinoma (IDC) from invasive lobular carcinoma (ILC)^31, 32^. Of 810 IDC and 204 ILC samples, 10 slides were removed for the same reason, leaving 1,004 WSIs that were split into 100, 201 and 703 slides.

#### Survival prediction

Survival prediction used the same slide representation as WSI classification and passed it to a discrete-time survival head^26, 33^. It was evaluated on TCGA-LUAD and TCGA-LUSC. Survival endpoints and censoring status were taken from TCGA. Continuous survival times were divided into four intervals at the quartiles of survival time among uncensored patients in the training split. The same boundaries were then applied to the validation and test splits, so that no information from these splits entered the discretization.

The head estimates the conditional hazard ℎ*_j_* (*x*) of patient *x* in interval *j*, from which the probability of surviving beyond time point *t_k_* follows as

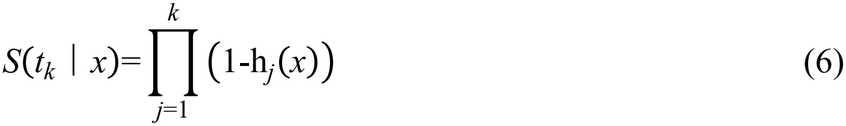

The model was trained with a weighted discrete-time negative log-likelihood:

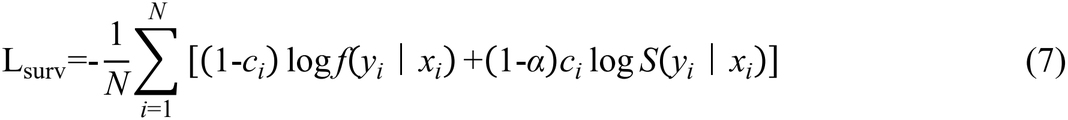

where *c_i_* = 0 marks an observed event and *c_i_* = 1 censoring, *f(y_i_*∣*x_i_)* is the probability density at the event time and *S*(*y_i_*|*x_i_*) the corresponding survival probability. The weight *α* adjusts the contribution of censored patients and was set to 0.15. Performance was measured by the C-index^34^. TCGA-LUAD was split into 106 training, 106 validation and 319 test slides, and TCGA-LUSC into 102, 102 and 308.

For survival analysis, patients were divided into high-risk and low-risk groups at the median predicted risk score. Survival in the two groups was estimated by the Kaplan–Meier method and compared with the log-rank test.

#### Patch classification

Patch classification read the fused representation of each patch directly, without MIL, and passed it to a linear classification head. It was evaluated with STEM, BLEEP, ST-Net and STImage as the synthesizers. Training used cross-entropy loss and the AdamW optimizer with an initial learning rate of 1 × 10^−4^, weight decay of 1 × 10^−5^ and a batch size of 128. Training ran for at most 300 epochs and stopped early after 50 epochs without improvement. Performance was measured by AUC and ACC.

Three datasets covered three organs and three label structures: a two-class tumour classification on breast tissue, a nine-class tissue classification on colorectal tissue and a two-class abnormality classification on gastric tissue.

BreakHis contains 7,909 H&E-stained images of benign and malignant breast tumours from 82 patients, of which 2,480 are benign and 5,429 malignant^37^. The images were captured at ×40, ×100, ×200 and ×400 magnification and were rescaled to 224 × 224 pixels. They were split in a ratio of 2.5:2:5.5 into 1,977 training, 1,582 validation and 4,350 test images.

CRC-100K contains 100,000 non-overlapping H&E-stained patches measuring 224 × 224 pixels at 0.5 μm per pixel, extracted from 86 colorectal WSIs^25^. The patches are annotated with nine tissue classes: adipose tissue, background, debris, lymphocytes, mucus, smooth muscle, normal colon mucosa, cancer-associated stroma and colorectal adenocarcinoma epithelium. A quarter of the patches, 25,000 in total, formed the training split, and a further 20%, 20,000 patches, formed the validation split. The paired CRC-VAL-HE-7K set of 7,180 patches came from 50 patients with no overlap with the source slides of CRC-100K and served as the test split.

GasHisSDB collects gastric histopathology images in two classes, normal and abnormal, where an abnormal image contains more than half of its area as cancerous tissue^38^. The database is organized into three sub-databases of different patch sizes, and the 160 × 160-pixel subset was used here. It contains 13,124 abnormal and 20,160 normal images, 33,284 in total. Images were rescaled to 224 × 224 pixels and split in a ratio of 2.5:2:5.5 into 8,321 training, 6,657 validation and 18,306 test images.

#### Image retrieval

Retrieval tests whether alignment alone reorganizes the neighbourhood structure of the morphology embedding. It therefore used the aligned morphology embedding *z*′_mor_ without fusion and trained no additional classifier. Retrieval was evaluated on CRC-100K with the four patch-level synthesizers. The gallery was built from the training images, and the CRC-VAL-HE-7K patches served as queries. Each embedding dimension was *z*-score normalized with the mean and standard deviation of the training set. The same parameters were applied to the queries. Gallery images were ranked by their *L*_2_ distance to each query. Performance was measured by ACC@1, ACC@3 and ACC@5.

#### Report generation

Report generation used HistGen^45^, with the aligned morphology embedding *z*′_mor_ in place of its original patch features. The embedding entered HistGen’s encoder and text decoder, and the fused representation was not used, so that the interface between image features and the language model remained as published. Experiments used the LUNG subset of TCGA WSI-Report, which contains 850 WSI–report pairs split approximately 1:2:7 into training, validation and test sets, with STEM and MISO as the synthesizers. Training used a learning rate of 1 × 10^−4^, a batch size of 1, weight decay of 5×10^-5^ and 40 epochs. Generated reports were scored against the reference reports by BLEU-1 to BLEU-4^42^, METEOR^43^ and ROUGE-L^44^.

#### Visual question answering

VQA used the WSI-VQA framework^47^, which consists of a patch-feature module, a question-encoding module and a Transformer encoder–decoder. Its patch features were replaced with the aligned morphology embedding *z*′_mor_. The encoder modelled the sequence of slide features. The decoder generated each answer autoregressively, conditioned on the question. The dataset comprised 929 WSIs and 8,256 question–answer pairs split approximately 1:2:7 into training, validation and test sets, with STEM and MISO as the synthesizers. Training ran for 50 epochs with a maximum feature sequence length of 8,000. Answers were scored against the reference answers with the same six metrics as report generation.

### Mechanistic analyses of the PAST framework

To examine how transcriptomic priors act within PAST (Fig. 1a, bottom right; Fig. 6), we analysed slide-level spatial attention, patch-type discrimination in representation space, expert contributions under routing-weight masking, and gene-level importance rankings.

#### Spatial attention

Spatial attention was read from the tissue-type-guided MIL layer. The softmax-normalized attention weight of each patch was mapped back to its WSI coordinates to generate patch-resolution attention maps. For cross-slide visualization, attention weights within each slide were min–max normalized to a 0–1 scale. For slides with pathologist-annotated tumour regions, T−N was computed from the unnormalized attention scores as the mean score in tumour regions minus the mean in non-tumour regions, and compared with the corresponding PFM-only baseline. Attention in the tumour interior and at the tumour margin was summarized by the regional mean weight *q*. The same mapping procedure was applied separately to the morphology expert and the transcriptomic expert, and each expert map was compared with the predicted expression of a reference gene and with the attention of the full PAST model.

#### Representation geometry

Patch representations were visualized with UMAP^50^ and *t*-SNE^36^ using the same patch features, with points coloured by tissue class. Visualizations were run separately for each PFM, each PAST configuration and the corresponding PFM-only baseline under fixed settings to compare class separation directly.

#### Expert masking

To measure each expert’s contribution to prediction, we set its routing weight to zero while keeping the other two experts active and re-evaluated performance. Masking was repeated for each expert across four ST synthesizers in the three tasks that read the fused representation: WSI classification, survival prediction and patch classification. Changes are reported relative to the unmasked model in percentage points for classification and in C-index units for survival prediction.

#### Gene attribution

Integrated gradients^51^ attributed subtype-classifier predictions to the 200 input features of the transcriptomic branch, which were ranked by mean attribution score. For each cancer type, five genes with reported specificity for that cancer were tracked in the ranking. To test whether the ranking depended on local patch-level correspondence, transcriptomic feature vectors were randomly exchanged among patches within each WSI, and attribution rankings were recomputed and compared at the same genes.

## Data Availability

All datasets used are available in the following public repositories. The HER2ST dataset can be accessed at Zenodo under accession code DOI: 10.5281/zenodo.4751624. Whole-slide images and clinical metadata for the TCGA-NSCLC, TCGA-LUAD, TCGA-LUSC and TCGA-BRCA cohorts were downloaded from the National Cancer Institute Genomic Data Commons Data Portal at https://portal.gdc.cancer.gov/. The BreakHis dataset is available at https://web.inf.ufpr.br/vri/databases/breast-cancer-histopathological-database-breakhis/. The NCT-CRC-HE-100K and CRC-VAL-HE-7K datasets can be accessed at Zenodo under accession code DOI: 10.5281/zenodo.1214456. The GasHisSDB dataset is available via Figshare at https://figshare.com/articles/dataset/GasHisSDB/15066147. The TCGA WSI-Report dataset is available via the HistGen repository at https://github.com/dddavid4real/HistGen. The WSI-VQA dataset can be accessed at https://github.com/cpystan/WSI-VQA.

## Code Availability

The codebase for this study is publicly available at: https://github.com/0Q5neAx/PAST.

## Author Contributions Statement

Y.-A.H. conceived and initiated the project, and designed the study jointly with Z.-A.H., Z.-H.Y., X.L. and C.Y. X.L. and C.Y. developed the PAST framework, implemented the codebase, conducted the benchmark experiments across all downstream tasks and performed the interpretability analyses under the guidance of Y.-A.H. G.C. and Z.G. assisted with dataset curation, experimental evaluation and figure preparation. P.H., L.W. and Z.W. contributed to methodological refinement, technical discussions and interpretation of the results. X.L. and C.Y. drafted the manuscript. Y.-A.H. coordinated the research, oversaw experimental validation and led manuscript revision, and Z.-A.H. and Z.-H.Y. supervised the study and critically reviewed the manuscript. All authors read and approved the final manuscript.

## Acknowledgements

This work was supported in part by the National Natural Science Foundation of China (62522316, 62472353).

## References

1. van der Laak, J., Litjens, G. & Ciompi, F. Deep learning in histopathology: the path to the clinic. Nat. Med. 27, 775–784 (2021).

2. Song, A.H. et al. Artificial intelligence for digital and computational pathology. Nat. Rev. Bioeng. 1, 930– 949 (2023).

3. Lu, M.Y. et al. A visual-language foundation model for computational pathology. Nat. Med. 30, 863–874 (2024).

4. Chen, R.J. et al. Towards a general-purpose foundation model for computational pathology. Nat. Med. 30, 850–862 (2024).

5. Huang, Z., Bianchi, F., Yuksekgonul, M., Montine, T.J. & Zou, J. A visual–language foundation model for pathology image analysis using medical Twitter. Nat. Med. 29, 2307–2316 (2023).

6. Xu, H. et al. A whole-slide foundation model for digital pathology from real-world data. Nature 630, 181– 188 (2024).

7. Zimmermann, E., et al. in arXiv (2024).

8. Wang, X. et al. A pathology foundation model for cancer diagnosis and prognosis prediction. Nature 634, 970–978 (2024).

9. Ding, T. et al. A multimodal whole-slide foundation model for pathology. Nat. Med. 31, 3749–3761 (2025).

10. Kather, J.N. et al. Pan-cancer image-based detection of clinically actionable genetic alterations. *Nat*. Cancer 1, 789–799 (2020).

11. Lipkova, J. et al. Artificial intelligence for multimodal data integration in oncology. Cancer Cell 40, 1095– 1110 (2022).

12. Ståhl, P.L. et al. Visualization and analysis of gene expression in tissue sections by spatial transcriptomics. Science 353, 78–82 (2016).

13. Rao, A., Barkley, D., França, G.S. & Yanai, I. Exploring tissue architecture using spatial transcriptomics. Nature 596, 211–220 (2021).

14. He, B. et al. Integrating spatial gene expression and breast tumour morphology via deep learning. *Nat*. Biomed. Eng. 4, 827–834 (2020).

15. Xie, R. et al. Spatially resolved gene expression prediction from histology images via bi-modal contrastive learning. Adv. Neural Inf. Process. Syst. 36, 70626–70637 (2023).

16. Tan, X. et al. Robust and interpretable prediction of gene markers and cell types from spatial transcriptomics data. Nat. Commun. 17, 1781 (2026).

17. Zhu, S., Zhu, Y., Tao, M. & Qiu, P. in Proc. International Conference on Learning Representations (2025).

18. Schmauch, B. et al. A deep learning-based multiscale integration of spatial omics with tumor morphology. Nat. Commun. 16, 11674 (2025).

19. Schmauch, B. et al. A deep learning model to predict RNA-Seq expression of tumours from whole slide images. Nat. Commun. 11, 3877 (2020).

20. Zhang, D. et al. Inferring super-resolution tissue architecture by integrating spatial transcriptomics with histology. Nat. Biotechnol. 42, 1372–1377 (2024).

21. Hoang, D.-T. et al. A deep-learning framework to predict cancer treatment response from histopathology images through imputed transcriptomics. *Nat*. Cancer 5, 1305–1317 (2024).

22. Radford, A. et al. Learning transferable visual models from natural language supervision. Proc. Mach. Learn. Res. 139, 8748–8763 (2021).

23. Khosla, P., et al. Supervised contrastive learning. Adv. Neural Inf. Process. Syst. 33, 18661–18673 (2020).

24. Jacobs, R.A., Jordan, M.I., Nowlan, S.J. & Hinton, G.E. Adaptive mixtures of local experts. Neural Comput. 3, 79–87 (1991).

25. Kather, J.N. et al. Predicting survival from colorectal cancer histology slides using deep learning: a retrospective multicenter study. PLoS Med. 16, e1002730 (2019).

26. Chen, R.J. et al. Pan-cancer integrative histology-genomic analysis via multimodal deep learning. Cancer Cell 40, 865–878 (2022).

27. Ilse, M., Tomczak, J. & Welling, M. Attention-based deep multiple instance learning. Proc. Mach. Learn. Res. 80, 2127–2136 (2018).

28. Lu, M.Y. et al. Data-efficient and weakly supervised computational pathology on whole-slide images. *Nat*. Biomed. Eng. 5, 555–570 (2021).

29. Cancer Genome Atlas Research Network Comprehensive molecular profiling of lung adenocarcinoma. Nature 511, 543–550 (2014).

30. Cancer Genome Atlas Research Network Comprehensive genomic characterization of squamous cell lung cancers. Nature 489, 519–525 (2012).

31. Cancer Genome Atlas Network Comprehensive molecular portraits of human breast tumours. Nature 490, 61–70 (2012).

32. Ciriello, G. et al. Comprehensive molecular portraits of invasive lobular breast cancer. Cell 163, 506–519 (2015).

33. Zadeh, S.G. & Schmid, M. Bias in cross-entropy-based training of deep survival networks. IEEE Trans. Pattern Anal. Mach. Intell. 43, 3126–3137 (2021).

34. Harrell, F.E., Jr, Califf, R.M., Pryor, D.B., Lee, K.L. & Rosati, R.A. Evaluating the yield of medical tests. JAMA 247, 2543–2546 (1982).

35. Cruz-Roa, A. et al. Accurate and reproducible invasive breast cancer detection in whole-slide images: a deep learning approach for quantifying tumor extent. Sci. Rep. 7, 46450 (2017).

36. van der Maaten, L. & Hinton, G. Visualizing data using t-SNE. J. Mach. Learn. Res. 9, 2579–2605 (2008).

37. Spanhol, F.A., Oliveira, L.S., Petitjean, C. & Heutte, L. A dataset for breast cancer histopathological image classification. IEEE Trans. Biomed. Eng. 63, 1455–1462 (2016).

38. Hu, W. et al. GasHisSDB: a new gastric histopathology image dataset for computer aided diagnosis of gastric cancer. Comput. Biol. Med. 142, 105207 (2022).

39. Chen, C. et al. Fast and scalable search of whole-slide images via self-supervised deep learning. *Nat*. Biomed. Eng. 6, 1420–1434 (2022).

40. Lu, M.Y. et al. A multimodal generative AI copilot for human pathology. Nature 634, 466–473 (2024).

41. Tran, M. et al. Generating dermatopathology reports from gigapixel whole slide images with HistoGPT. Nat. Commun. 16, 4886 (2025).

42. Papineni, K., Roukos, S., Ward, T. & Zhu, W.-J. in Proc. 40th Annual Meeting of the Association for Computational Linguistics 311–318 (ACL, 2002).

43. Banerjee, S. & Lavie, A. in Proc. ACL Workshop on Intrinsic and Extrinsic Evaluation Measures for Machine Translation and/or Summarization 65–72 (ACL, 2005).

44. Lin, C.-Y. in Text Summarization Branches Out 74–81 (ACL, 2004).

45. Guo, Z. et al. in Proc. International Conference on Medical Image Computing and Computer-Assisted Intervention 189–199 (Springer, 2024).

46. Kefeli, J. & Tatonetti, N. TCGA-Reports: a machine-readable pathology report resource for benchmarking text-based AI models. Patterns 5, 100933 (2024).

47. Chen, P., Zhu, C., Zheng, S., Li, H. & Yang, L. in Proc. European Conference on Computer Vision 401–417 (Springer, 2024).

48. Abd El-Rehim, D.M., et al. Expression of luminal and basal cytokeratins in human breast carcinoma. J. Pathol. 203, 661–671 (2004).

49. Menendez, J.A. & Lupu, R. Fatty acid synthase and the lipogenic phenotype in cancer pathogenesis. Nat. Rev. Cancer 7, 763–777 (2007).

50. Becht, E. et al. Dimensionality reduction for visualizing single-cell data using UMAP. Nat. Biotechnol. 37, 38–44 (2019).

51. Sundararajan, M., Taly, A. & Yan, Q. Axiomatic attribution for deep networks. Proc. Mach. Learn. Res. 70, 3319–3328 (2017).

52. Wang, X.-N. et al. Trefoil factor 3 as a novel biomarker to distinguish between adenocarcinoma and squamous cell carcinoma. Medicine 94, e860 (2015).

53. Moldvay, J. et al. Distinct claudin expression profile in histologic subtypes of lung cancer. Lung Cancer 57, 159–167 (2007).

54. Rekhtman, N., Ang, D.C., Sima, C.S., Travis, W.D. & Moreira, A.L. Immunohistochemical algorithm for differentiation of lung adenocarcinoma and squamous cell carcinoma based on large series of whole-tissue sections with validation in small specimens. Mod. Pathol. 24, 1348–1359 (2011).

55. Kufe, D.W. Mucins in cancer: function, prognosis and therapy. Nat. Rev. Cancer 9, 874–885 (2009).

56. Koh, H.M. et al. Prognostic role of S100A8 and S100A9 protein expressions in non-small cell carcinoma of the lung. J. Pathol. Transl. Med. 53, 13–22 (2019).

57. Nouh, M.A. et al. Cathepsin B: a potential prognostic marker for inflammatory breast cancer. J. Transl. Med. 9, 1 (2011).

58. Musgrove, E.A., Caldon, C.E., Barraclough, J., Stone, A. & Sutherland, R.L. Cyclin D as a therapeutic target in cancer. Nat. Rev. Cancer 11, 558–572 (2011).

59. Bae, Y.K. et al. Fibronectin expression in carcinoma cells correlates with tumor aggressiveness and poor clinical outcome in patients with invasive breast cancer. Hum. Pathol. 44, 2028–2037 (2013).

60. Jaume, G. et al. HEST-1k: a dataset for spatial transcriptomics and histology image analysis. Adv. Neural Inf. Process. Syst. 37, 53798–53833 (2024).

61. Jaume, G. et al. in Proc. IEEE/CVF Conference on Computer Vision and Pattern Recognition 9632–9644 (IEEE, 2024).

62. Andersson, A. et al. Spatial deconvolution of HER2-positive breast cancer delineates tumor-associated cell type interactions. Nat. Commun. 12, 6012 (2021).

63. Cable, D.M. et al. Cell type-specific inference of differential expression in spatial transcriptomics. Nat. Methods 19, 1076–1087 (2022).

64. Janesick, A. et al. High resolution mapping of the breast cancer tumor microenvironment using integrated single cell, spatial and in situ analysis. Nat. Commun. 14, 8353 (2023).

65. Goode, A., Gilbert, B., Harkes, J., Jukic, D. & Satyanarayanan, M. OpenSlide: a vendor-neutral software foundation for digital pathology. J. Pathol. Inform. 4, 27 (2013).

