## supplementray files for "PAST: enhancing pathology foundation models with synthesized spatial transcriptomics in a composable framework"

[1]School of Computer Science, Northwestern Polytechnical University, Xi’an, China.
[2]Department of Computer Science, City University of Hong Kong (Dongguan), Dongguan, China.
[3]Xinjiang Technical Institute of Physics and Chemistry, Chinese Academy of Sciences, Urumqi, China.
[4]University of Chinese Academy of Sciences, Beijing, China.
[5]School of Computer Science and Technology, China University of Mining and Technology, Xuzhou, China.
[†]These authors contributed equally: Xinyuan Li, Chunhui Yang.
[*]Corresponding authors: Yu-An Huang (yuanhuang@nwpu.edu.cn); Zhi-An Huang (huang.za@cityu-dg.edu.cn); Zhu-Hong You (zhuhongyou@nwpu.edu.cn).


### Contents

#### Supplementary Figures


**Supplementary Fig. 1** | Two-dimensional slice heatmaps of relative performance gains across the combinatorial benchmark 2

**Supplementary Fig. 2** | Cohort-specific WSI classification, pooled survival prediction and Virchow2 risk stratification 3

**Supplementary Fig. 3** | Per-dataset patch classification performance and additional misclassified CRC-100K examples 4

**Supplementary Fig. 4** | Two-dimensional t-SNE visualizations of CRC-100K patch representations across all five PFMs and four ST synthesizers 5

**Supplementary Fig. 5** | UMAP visualizations of patch embeddings across all five PFMs on TCGA-NSCLC and TCGA-BRCA 6


#### Supplementary Tables


**Supplementary Table 1** | Summary of experimental configurations and run counts across downstream task categories, datasets and spatial transcriptomics synthesizers 7

**Supplementary Table 2** | Whole-slide pathology report generation performance on the TCGA WSI-Report dataset across six language-quality metrics 8

**Supplementary Table 3** | Visual question answering performance on the WSI-VQA dataset across six language-quality metrics 9

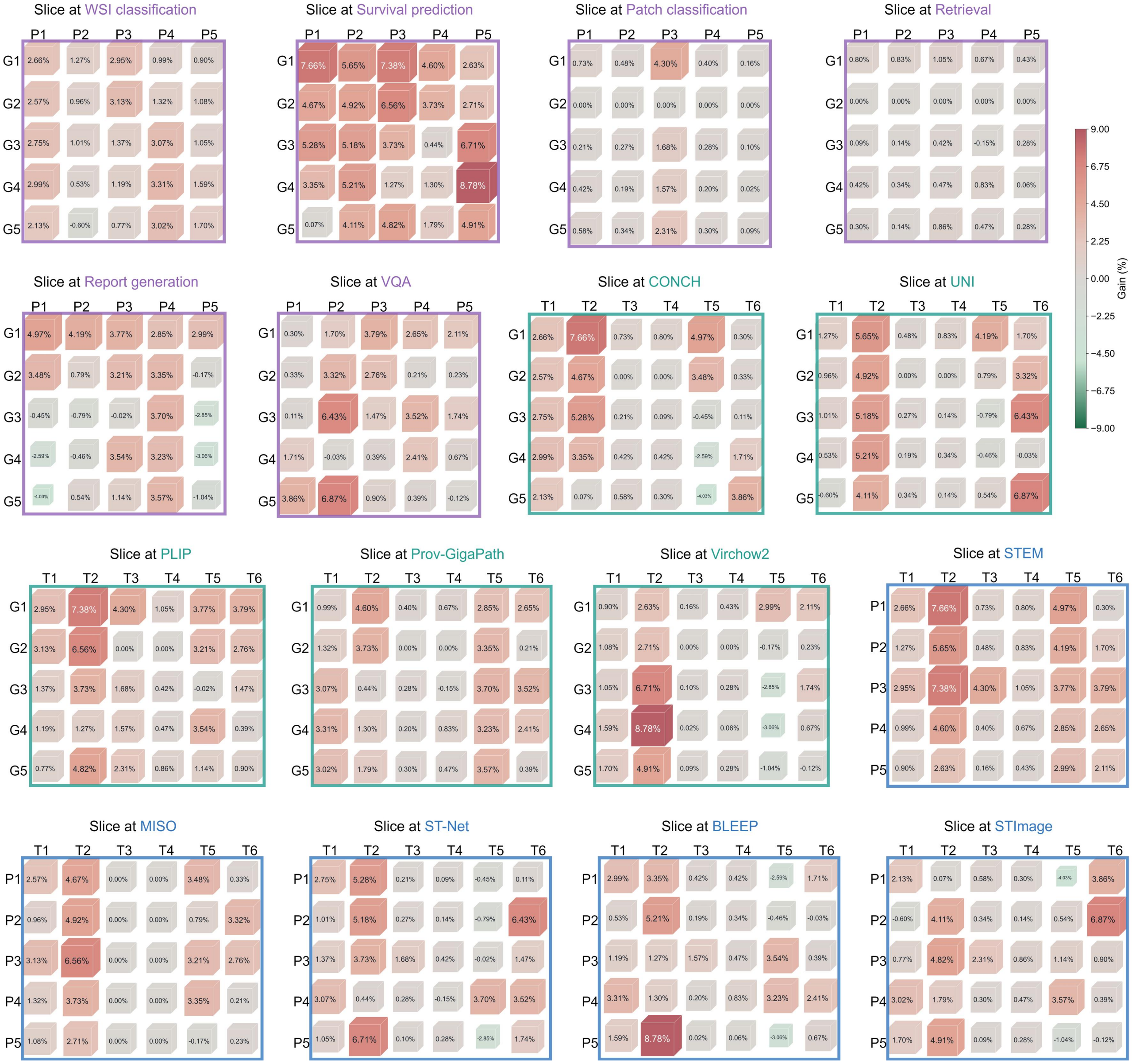


**Supplementary Fig. 1 | Two-dimensional slice heatmaps of relative performance gains across the combinatorial benchmark.** Two-dimensional slices of the three-dimensional benchmark tensor in Fig. 2a, showing relative percentage gains (%) of PAST over the matched PFM-only baseline across all combinations of five pathology foundation models (P1–P5: CONCH, UNI, PLIP, Prov-GigaPath and Virchow2), five spatial transcriptomics (ST) synthesis methods (G1–G5: STEM, MISO, ST-Net, BLEEP and STImage) and six task families (T1–T6: WSI classification, survival prediction, patch classification, image retrieval, report generation and VQA). Purple, teal and blue borders denote slices fixed by task family (six panels), PFM (five panels) and ST synthesis method (five panels), respectively. Cell values report percentage gains; grey cells (0.00% for MISO on T3 and T4) denote unevaluated standalone patch settings lacking slide-level coordinates.

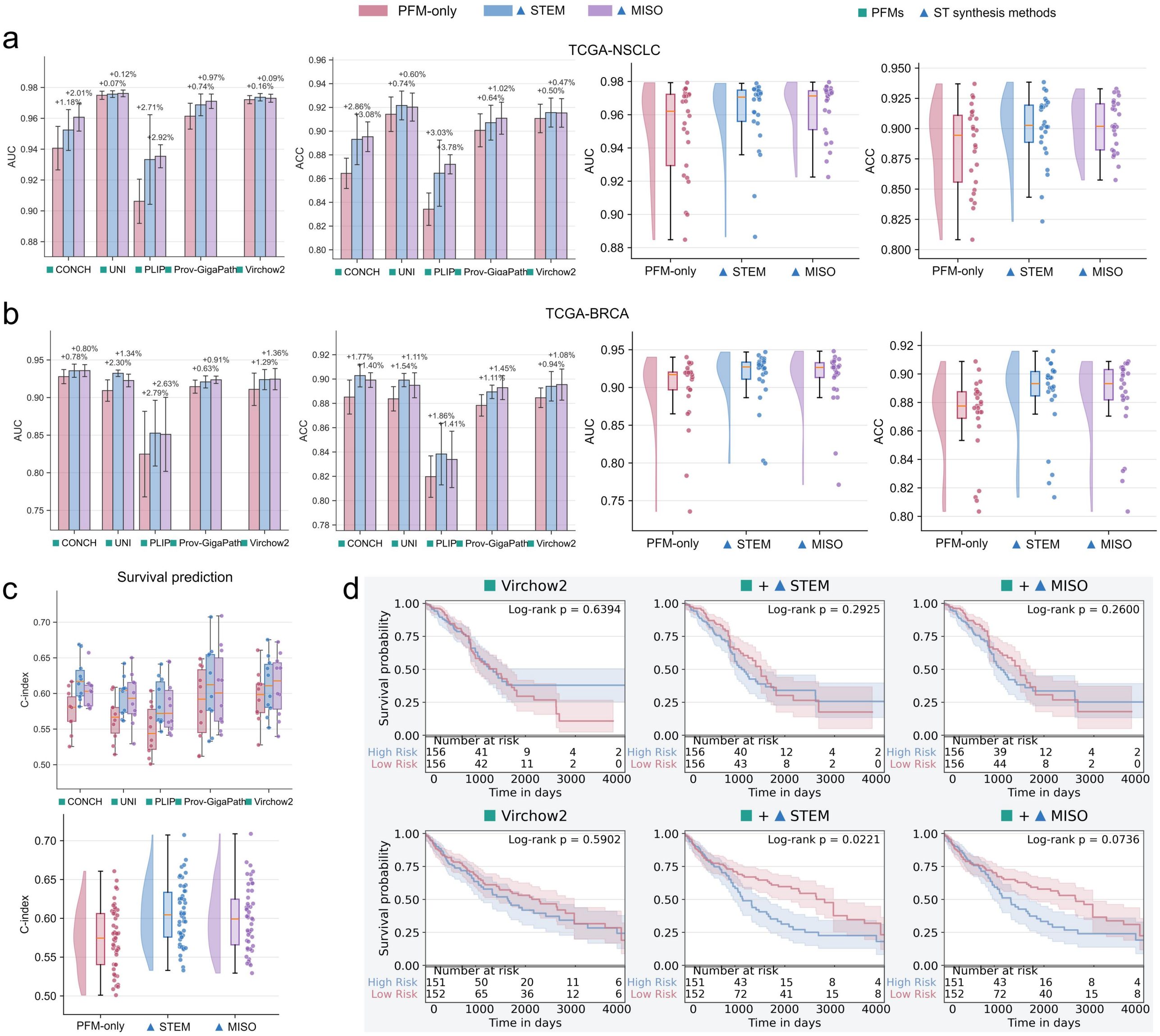


**Supplementary Fig. 2 | Cohort-specific WSI classification, pooled survival prediction and Virchow2 risk stratification.** **a**,**b**, Per-PFM bar charts (left two panels) and pooled distributions across all five PFMs (right two panels; $n = 25$ runs per condition, five repeats per PFM) of AUC and accuracy (ACC) on TCGA-NSCLC (**a**) and TCGA-BRCA (**b**), comparing PFM-only baselines with PAST coupled with STEM or MISO. Error bars show variation across five runs and numbers above bars indicate gains over the matched PFM-only baseline. **c**, C-index for survival prediction pooled across TCGA-LUAD and TCGA-LUSC, grouped by PFM (top; $n = 10$ runs per box) or pooled across all five PFMs (bottom; $n = 50$ runs per condition). In **a**–**c**, points denote individual runs, orange lines mark means, boxes span the interquartile range (IQR; 25th–75th percentiles), whiskers extend to 1.5 × IQR and half-violins show kernel density. **d**, Kaplan–Meier survival curves for Virchow2 alone and with STEM or MISO on TCGA-LUAD (top; high risk $n = 156$, low risk $n = 156$) and TCGA-LUSC (bottom; high risk $n = 151$, low risk $n = 152$), split at the median predicted risk score. Shaded bands indicate 95% confidence intervals and $P$ values are from two-sided log-rank tests; numbers at risk are shown below each panel.

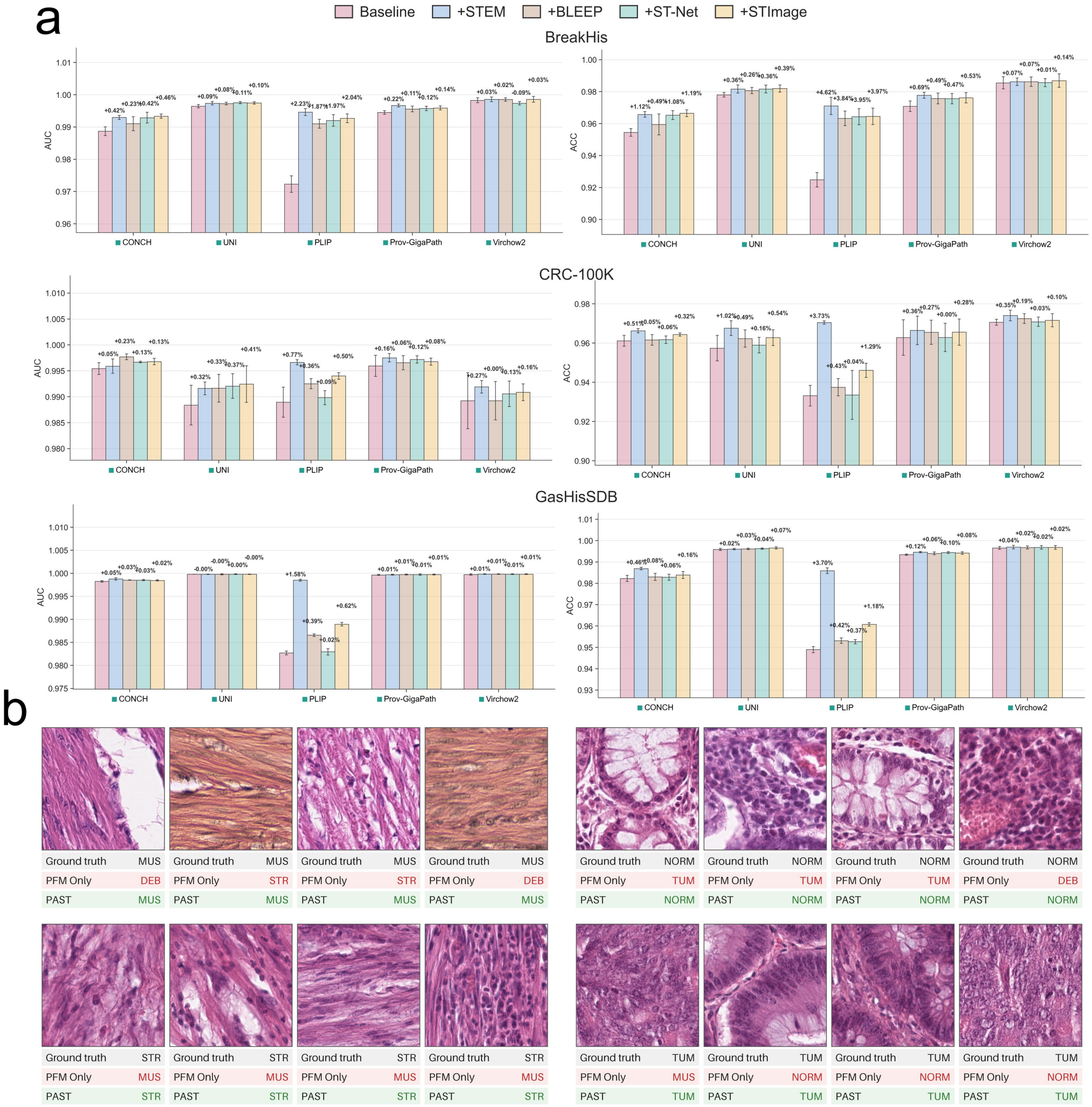


**Supplementary Fig. 3 | Per-dataset patch classification performance and additional misclassified CRC-100K examples.** **a**, AUC (left) and ACC (right) across all five PFMs on BreakHis (top), CRC-100K (middle) and GasHisSDB (bottom), comparing the PFM-only baseline with PAST augmented using STEM, BLEEP, ST-Net or STImage. Bars and error bars summarize five repeated runs, with gains over the matched PFM-only baseline annotated above each bar. **b**, Representative CRC-100K patches misclassified by the PFM-only baseline and correctly classified by PAST across the remaining four tissue classes complementing Fig. 4d: smooth muscle (MUS), normal colon mucosa (NORM), cancer-associated stroma (STR) and colorectal adenocarcinoma epithelium (TUM), with ground-truth and predicted labels (DEB, debris) listed beneath each patch.

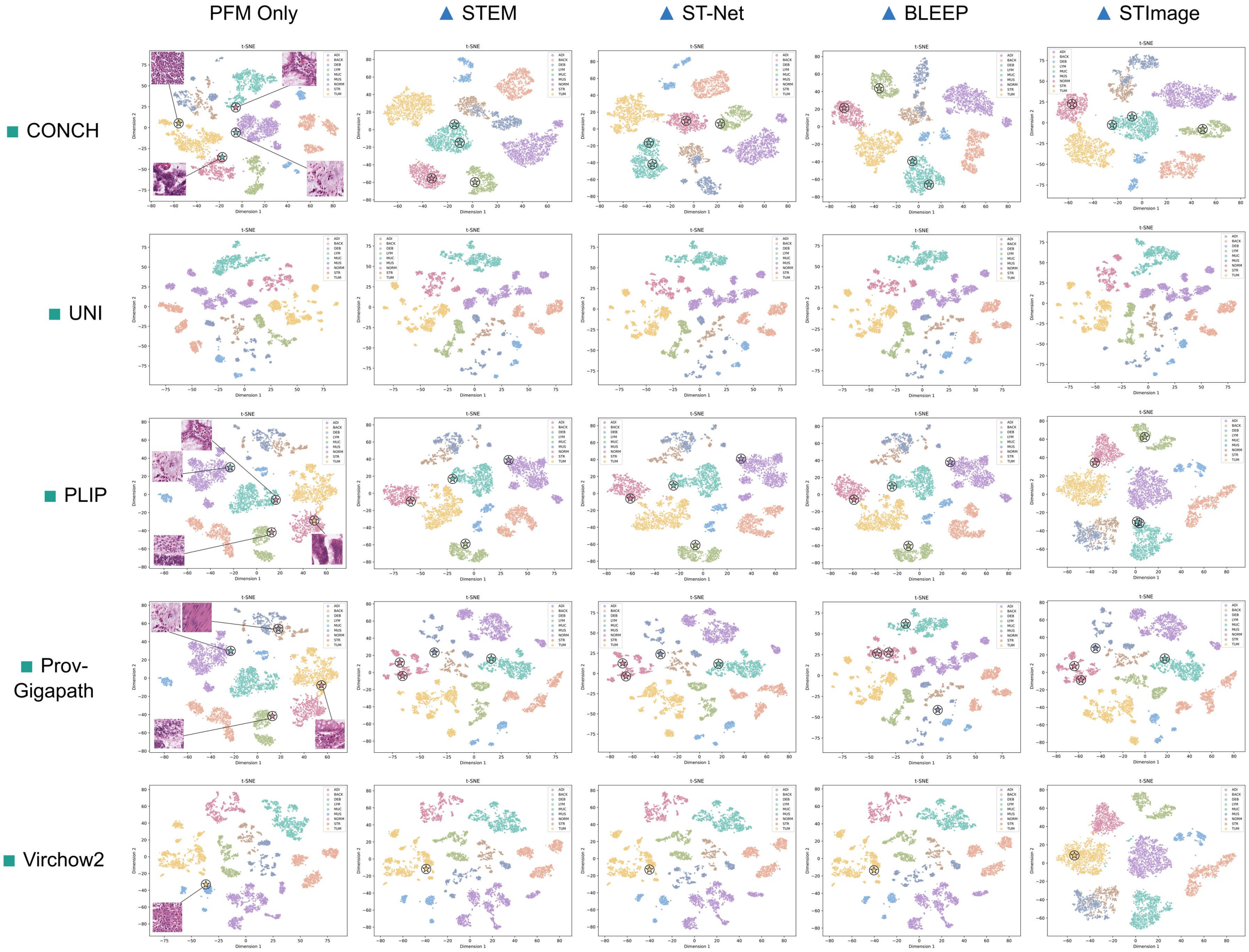


**Supplementary Fig. 4 | Two-dimensional t-SNE visualizations of CRC-100K patch representations across all five PFMs and four ST synthesizers.** Full matrix of two-dimensional t-SNE embeddings of CRC-100K patch features across five PFMs (rows: CONCH, UNI, PLIP, Prov-GigaPath and Virchow2) and five configurations (columns: PFM-only baseline, STEM, ST-Net, BLEEP and STImage), extending Fig. 4f. Points are coloured by the nine annotated CRC-100K tissue classes: adipose tissue (ADI), background (BACK), debris (DEB), lymphocytes (LYM), mucus (MUC), smooth muscle (MUS), normal colon mucosa (NORM), cancer-associated stroma (STR) and colorectal adenocarcinoma epithelium (TUM). Circled stars (with corresponding H&E patch thumbnails shown in the PFM-only column where highlighted) mark representative patches misclassified by the PFM-only baseline and repositioned into their true tissue-class clusters after PAST augmentation.

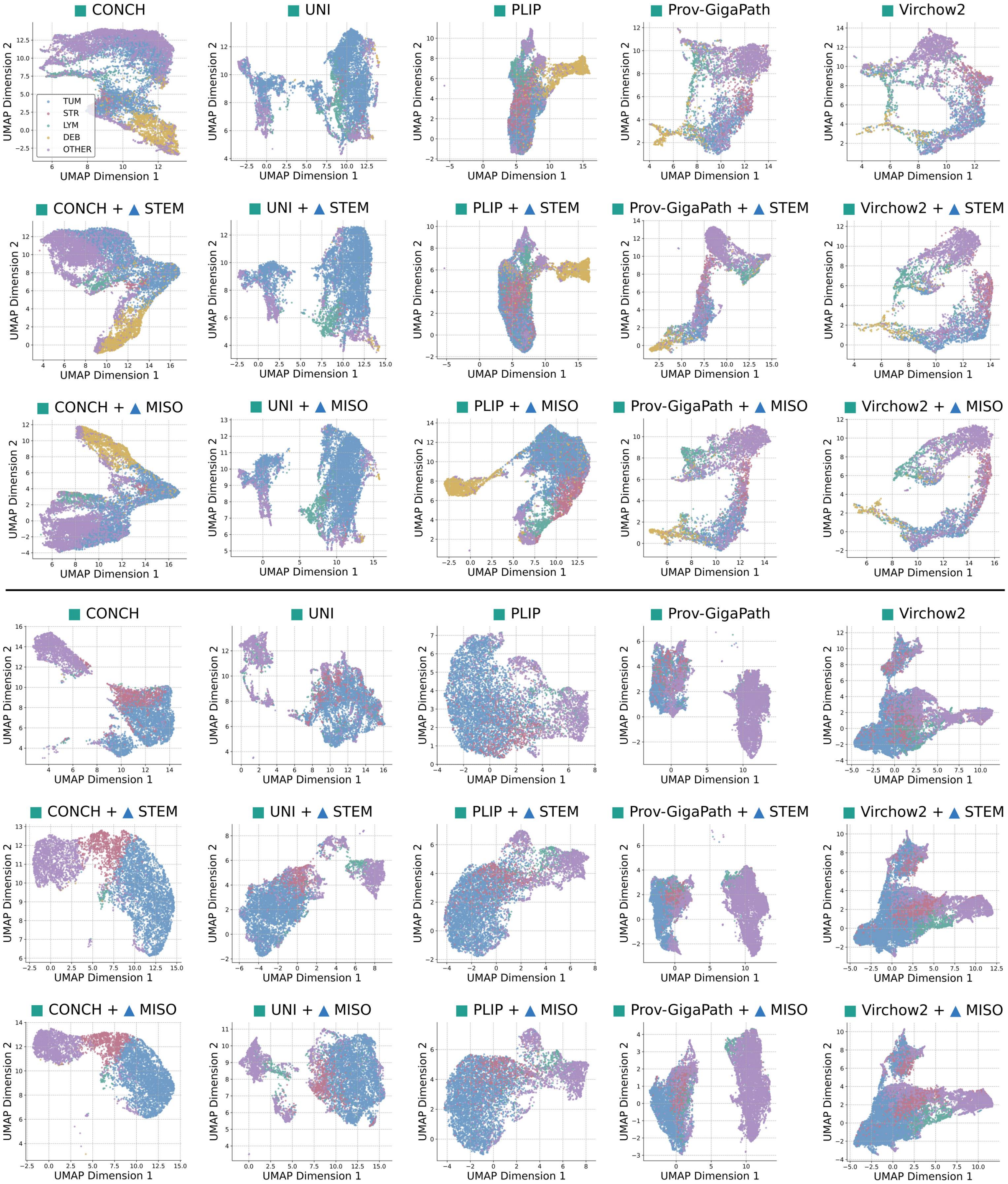


**Supplementary Fig. 5 | UMAP visualizations of patch embeddings across all five PFMs on TCGA-NSCLC and TCGA-BRCA.** Two-dimensional UMAP embeddings of patch representations across five PFMs (columns: CONCH, UNI, PLIP, Prov-GigaPath and Virchow2) under PFM-only, STEM-augmented and MISO-augmented configurations (rows within each cohort block) on TCGA-NSCLC (top three rows) and TCGA-BRCA (bottom three rows), extending Fig. 6b,c. Points are coloured by five histological tissue classes: tumour (TUM), stroma (STR), lymphocyte (LYM), debris (DEB) and other tissue (OTHER).

**Supplementary Table 1 | Summary of experimental configurations and run counts across downstream task categories, datasets and spatial transcriptomics synthesizers.**

| Task category | Dataset / Cohort | STEM | MISO | BLEEP | ST-Net | STImage |
| --- | --- | --- | --- | --- | --- | --- |
| WSI classification | TCGA-NSCLC | 5× | 5× | 1× | 1× | 1× |
| WSI classification | TCGA-BRCA | 5× | 5× | 1× | 1× | 1× |
| Survival prediction | TCGA-LUAD | 5× | 5× | 1× | 1× | 1× |
| Survival prediction | TCGA-LUSC | 5× | 5× | 1× | 1× | 1× |
| Patch classification | BreakHis | 5× | N/A | 5× | 5× | 5× |
| Patch classification | CRC-100K | 5× | N/A | 5× | 5× | 5× |
| Patch classification | GasHisSDB | 5× | N/A | 5× | 5× | 5× |
| Image retrieval | CRC-100K | 5× | N/A | 5× | 5× | 5× |
| Report generation | TCGA WSI-Report | 5× | 5× | 1× | 1× | 1× |
| Visual question answering | WSI-VQA | 5× | 5× | 1× | 1× | 1× |

Each non-N/A entry covers all five pathology foundation models (CONCH, UNI, PLIP, Prov-GigaPath and Virchow2). 5× denotes configurations evaluated across five repeated runs and included in paired statistical comparisons (Fig. 2b). 1× denotes single-run configurations included in the combinatorial benchmark overview (Fig. 2a) but excluded from paired hypothesis testing. N/A indicates not applicable because MISO does not generate standalone patch-level predictions.

**Supplementary Table 2 | Whole-slide pathology report generation performance on the TCGA WSI-Report dataset across six language-quality metrics.**

| | **BLEU-1** | | | **BLEU-2** | | | **BLEU-3** | | |
|---|---|---|---|---|---|---|---|---|---|
| **PFM** | **PFM-only** | **+STEM** | **+MISO** | **PFM-only** | **+STEM** | **+MISO** | **PFM-only** | **+STEM** | **+MISO** |
| CONCH | 0.4720 | **0.4955** | 0.4884 | 0.3344 | **0.3504** | 0.3486 | 0.2329 | **0.2474** | 0.2460 |
| UNI | 0.5020 | **0.5231** | 0.5060 | 0.3539 | **0.3702** | 0.3590 | 0.2461 | **0.2577** | 0.2522 |
| PLIP | 0.4629 | **0.4803** | 0.4777 | 0.3306 | **0.3419** | 0.3412 | 0.2329 | **0.2423** | 0.2416 |
| Prov-GigaPath | 0.4885 | 0.5025 | **0.5049** | 0.3439 | 0.3534 | **0.3573** | 0.2397 | 0.2455 | **0.2503** |
| Virchow2 | 0.4919 | **0.5067** | 0.4911 | 0.3470 | **0.3582** | 0.3478 | 0.2419 | **0.2492** | 0.2444 |

| | **BLEU-4** | | | **METEOR** | | | **ROUGE-L** | | |
|---|---|---|---|---|---|---|---|---|---|
| **PFM** | **PFM-only** | **+STEM** | **+MISO** | **PFM-only** | **+STEM** | **+MISO** | **PFM-only** | **+STEM** | **+MISO** |
| CONCH | 0.1667 | **0.1764** | 0.1750 | 0.3662 | **0.3721** | 0.3683 | 0.3908 | **0.3976** | 0.3955 |
| UNI | 0.1729 | **0.1803** | 0.1774 | 0.3723 | **0.3765** | 0.3717 | 0.3941 | **0.4002** | 0.3971 |
| PLIP | 0.1645 | **0.1749** | 0.1726 | 0.3625 | 0.3678 | **0.3727** | 0.3919 | **0.3993** | 0.3990 |
| Prov-GigaPath | 0.1683 | 0.1725 | **0.1768** | 0.3706 | **0.3743** | 0.3715 | 0.3952 | **0.3957** | 0.3951 |
| Virchow2 | 0.1698 | **0.1754** | 0.1734 | 0.3704 | **0.3722** | 0.3686 | 0.3914 | **0.3957** | 0.3935 |

Performance is evaluated across five pathology foundation models (PFMs) using raw visual embeddings (PFM-only) or morphology embeddings aligned with STEM (+STEM) or MISO (+MISO) priors. Bold values indicate the highest score within each PFM and metric.

**Supplementary Table 3 | Visual question answering performance on the WSI-VQA dataset across six language-quality metrics.**

| | **BLEU-1** | | | **BLEU-2** | | | **BLEU-3** | | |
|---|---|---|---|---|---|---|---|---|---|
| **PFM** | **PFM-only** | **+STEM** | **+MISO** | **PFM-only** | **+STEM** | **+MISO** | **PFM-only** | **+STEM** | **+MISO** |
| CONCH | 0.3567 | 0.3577 | **0.3578** | 0.3039 | 0.3078 | **0.3083** | 0.2781 | **0.2904** | 0.2898 |
| UNI | 0.3527 | 0.3587 | **0.3644** | 0.2923 | 0.3039 | **0.3134** | 0.2753 | **0.2845** | 0.2837 |
| PLIP | 0.3465 | **0.3597** | 0.3561 | 0.2896 | **0.2993** | 0.2984 | 0.2651 | **0.2773** | 0.2770 |
| Prov-GigaPath | 0.3571 | **0.3666** | 0.3579 | 0.3011 | **0.3105** | 0.3086 | 0.2764 | 0.2886 | **0.2898** |
| Virchow2 | 0.3544 | **0.3619** | 0.3552 | 0.3016 | **0.3093** | 0.3029 | 0.2776 | **0.2911** | 0.2808 |

| | **BLEU-4** | | | **METEOR** | | | **ROUGE-L** | | |
|---|---|---|---|---|---|---|---|---|---|
| **PFM** | **PFM-only** | **+STEM** | **+MISO** | **PFM-only** | **+STEM** | **+MISO** | **PFM-only** | **+STEM** | **+MISO** |
| CONCH | 0.1392 | 0.1500 | **0.1520** | 0.2128 | **0.2160** | 0.2155 | 0.4294 | **0.4327** | 0.4308 |
| UNI | 0.1382 | 0.1443 | **0.1509** | 0.2091 | 0.2140 | **0.2194** | 0.4325 | **0.4395** | 0.4375 |
| PLIP | 0.1359 | **0.1476** | 0.1449 | 0.2070 | **0.2130** | 0.2116 | 0.4244 | **0.4338** | 0.4315 |
| Prov-GigaPath | 0.1432 | **0.1533** | 0.1517 | 0.2137 | **0.2172** | 0.2159 | 0.4320 | **0.4393** | 0.4371 |
| Virchow2 | 0.1405 | **0.1491** | 0.1453 | 0.2114 | **0.2169** | 0.2137 | 0.4280 | **0.4358** | 0.4356 |

Performance is evaluated across five pathology foundation models (PFMs) using raw visual embeddings (PFM-only) or morphology embeddings aligned with STEM (+STEM) or MISO (+MISO) priors. Bold values indicate the highest score within each PFM and metric.
